# HLA-I immunopeptidome shifts reveal shared antigen-processing responses across human genotypes

**DOI:** 10.64898/2026.11.30.770401

**Authors:** Amir Asiaee, Simon A. Mallal, Nebojša Jojić

**Affiliations:** Department of Biostatistics, Vanderbilt University Medical Center, Nashville, Tennessee, United States of America; Department of Medicine, Vanderbilt University Medical Center, Nashville, Tennessee, United States of America; Institute for Immunology and Infectious Diseases, Murdoch University, Perth, Western Australia, Australia; Microsoft Research, Redmond, Washington, United States of America

## Abstract

HLA class I (HLA-I) peptides display intracellular states to CD8^+^ T cells, but whether shifts in collective peptide composition generalize across polymorphic HLA genotypes is unknown. Integrating 11 human cohorts, we analyzed paired within-donor changes in the positional amino-acid composition of presented 9-mer peptides. Across 16 lineages, full P1–P9 positional shifts distinguished interferon-*γ* from MAPK inhibition across held-out studies and lineages (AUROC 0.788), outperforming HLA-anchor and peptide-identity representations, and separated sensitive from resistant melanoma across zero shared four-digit HLA alleles. Decomposition of cross-study classifier separation attributed 76.8% to within-locus motif remodeling and 23.2% to HLA locus reallocation. Primary tumors, pancreatic *β*-cells under interferon-*α*, and antigen-processing knockouts linked these signatures to ubiquitylation, HLA-B redistribution, ERAP1/tapasin editing, and TAP-independent signal-peptide routing. Pretreatment peptide abundance predicted sustained high-level presentation after interferon-*γ* (AUROC 0.869). Thus, paired immunopeptidomes reveal shared antigen-processing responses despite HLA polymorphism.

**Highlights:**

- Full P1–P9 HLA-I shifts distinguish IFN-γ from MAPK blockade across studies
- Within-locus motif remodeling accounts for 76.8% of cross-study separation
- Ubiquitylation, ERAP1, tapasin, and signal-peptide bypass shape HLA-I display
- Pretreatment HLA-I abundance predicts sustained high presentation after IFN-γ

**In Brief:** Asiaee et al. show that paired within-donor shifts in 9-mer HLA-I peptide composition distinguish inflammatory from MAPK-inhibited states across human genotypes. Within-locus motif remodeling, locus reallocation, and core antigen-processing pathways drive these signatures, while pretreatment peptide abundance predicts sustained presentation after interferon exposure.

## Introduction

Nucleated human cells continuously display thousands of endogenous 8–11-residue peptides on cell-surface human leukocyte antigen class I (HLA-I) molecules for surveillance by CD8^+^ T-cell receptors (TCRs) [1]. Over the past decade, computational immunopeptidomics has made major advances on the *forward problem*: given a donor’s HLA genotype and intracellular transcript or protein abundance, predict which individual peptides will bind and appear on the cell surface [2–5]. Here we formulate and test the complementary *inverse problem*: can the collective amino-acid distribution of surface HLA-I peptides—normalized to remove total HLA abundance and agnostic to exact peptide identity and donor HLA genotype—decode intracellular signaling perturbations across genetically unrelated humans, and which intracellular mechanisms actually generate that readout?

Answering this inverse question requires distinguishing two competing views of the HLA-I immunopeptidome. Under a passive protein-stock view, surface ligands mirror mature intracellular protein or mRNA levels, implying that individual peptides should track parent-protein fold changes and single tumor biopsies should decode bulk transcriptional programs. Yet proteasomal peptide supply draws heavily on polyubiquitylated substrates, rapidly turned-over proteins, and nascent polypeptides rather than static mature protein pools [6–11], causing individual ligand changes to diverge sharply from whole-cell protein abundance [12–19]. Under an active processing-channel view, intracellular signaling states instead rewire a shared intracellular assembly line—the antigen processing and presentation machinery (APPM). Cytosolic precursors enter the endoplasmic reticulum (ER) through TAP1/TAP2 while cleaved N-terminal signal sequences bypass TAP co-translationally [20, 21]; ERAP1 trims extended precursors toward 8–9-mers [22, 23]; and tapasin (TAPBP), ERp57 (PDIA3), calreticulin (CALR), and glucosidase II (GANAB) edit the bound repertoire by peptide-groove stability [24, 25]. Under inflammatory cytokines, immunoproteasome subunits (*β*1i*/β*2i*/β*5i) shift cleavage toward hydrophobic C-termini [26–29], while an interferon-stimulated response element (ISRE) in *HLA-B* expands HLA-B heavy chains [30–34]. Although donor HLA polymorphism [35, 36], stromal and immune cellular admixture [37, 38], and detection-floor dropout [39, 40] obscure single tumor snapshots, these shared processing rules suggest that *paired within-donor shifts* in collective 9-mer sequence composition should cancel static donor polymorphism and transfer across unrelated genotypes.

To test this inverse sensing hypothesis systematically, we integrated 11 multimodal human cohorts spanning cell lines, patient-derived organoids (PDOs), primary tumors, and CRISPR knockouts (Table 1). First, we falsify passive single-snapshot decoding: mature parent proteins explain under 16% of single-peptide remodeling, sibling peptides from the same protein diverge under interferon-*γ* (IFN-*γ*), and donor HLA diversity plus vascular and myeloid stromal infiltration confound baseline-free medulloblastoma biopsies [41], establishing why paired baselines are essential. Second, we show that paired 9-mer compositional shifts distinguish IFN-*γ* from mitogen-activated protein kinase (MAPK) blockade across 16 human lineages and five studies [13, 16, 18, 42, 43], survive removing top source genes, and separate drug-sensitive from double-resistant SK-Mel-28 melanoma despite sharing zero four-digit HLA alleles with training lines. Using an exact symmetric Kitagawa–Oaxaca mixture decomposition, we separate this cross-genotype transfer into within-locus motif remodeling and between-locus reallocation, and validate both levers with frozen parameters on type-I IFN-*α*-stimulated pancreatic *β*-cells [34] and isogenic APPM-knockout HAP1 cells under IFN-*γ* [44].

**Table 1.** Eleven multimodal human cohorts integrated for discovery, mechanistic mapping, and independent external validation. All raw and processed public accessions were verified against ProteomeXchange/PRIDE, MassIVE, and NCBI GEO records.

| **Cohort** | **Accessions** | **Biological system & sample units** | **Assay modalities** | **Design & provenance structure** |
|---|---|---|---|---|
| **A. Core discovery, transfer, and mechanistic cohorts (**9 **cohorts)** |  |  |  |  |
| Stopfer CDK4/6i melanoma [15] | PXD017407, GSE144373 | 4 melanoma lines (SKMEL5/28/2, IPC298); palbociclib CDK4/6i vs. DMSO (*n* = 48 TMT labels) | HipMHC TMT HLA-I; RNA-seq (SKMEL5) | Fixed lower-DMSO vs. upper-drug TMT channel assignment; channel-ordering provenance check outside the 35-contrast benchmark |
| Newey colorectal organoid [17, 42] | PXD014017, PXD031634 | Colorectal PDOs (CRC01/04/05/08); IFN-*γ* vs. trametinib (*n* = 34 obs. in 2018) + untreated/IFN-*γ* | Label-free Orbitrap HLA-I (PXD014017); CRC01/04/05 proteome (PXD031634) & RNA | Same-era 2018 IFN-*γ* vs. MEKi test; 8 paired contrasts; HLA-B siblings |
| Velz medulloblastoma [41] | PXD043770, GSE238195, GSE250586 | *N* = 28 primary human medulloblastomas across WNT, SHH, Group 3, and Group 4 | Label-free HLA-I, bulk RNA-seq, 850k methylation | Cross-patient single-biopsy decoding & stromal admixture analysis |
| Bathini MHC1-TIP [13] | PXD065279 | 3 colorectal PDOs (ITO57T, ITO58M, ITO66T ± IFN-*γ*, *n* = 3/grp) & A375 (± TGF-*β*) | Single-tube Astral DDA (PDO HLA-I) & DIA (A375 HLA-I, proteomes) | 24 h mild-acid surface HLA-I elution & matched proteome from same sample |
| Chong ovarian [43] | PXD006939 | Ovarian carcinoma UWB1.289 ± IFN-*γ* (*n* = 4 HLA-I reps/group; *n* = 4 proteome reps/group) | Label-free Orbitrap HLA-I + whole proteome | Deep inflammatory remodeling (46.2% attrition of matched E2F-target pairs under IFN-*γ*) |
| Shapiro HAP1 knockout [25] | PXD056426 | Human haploid HAP1 WT (*n* = 3 bio. reps) + 11 CRISPR APPM knockouts (*n* = 3 bio. reps/KO) | Label-free HLA-I + whole proteome | *TAP1* and *TAP2* knockouts share exact 2020-11-27 HLA-I MS batch with WT |
| Abelin MONTE LUAD [45] | MSV000090437 | *N* = 10 primary human lung adenocarcinomas in serial flow-through (FT) and independent non-depleted (noIP) workflows | HLA-I, HLA-II, proteome, K-*ε*-GG Ub, phospho, acetyl | Six-omic primary tumor cohort; independent noIP aliquots avoid IP depletion |
| Stopfer MEKi melanoma [16] | PXD029860, GSE185284 | 6 melanoma lines (SKMEL5/28/2, IPC298, A375, RPMI7951) MEKi ± BRAFi & 1–5d xenografts | HipMHC TMT HLA-I; SKMEL5 RNA, proteome & Ub | 13 paired MAPK-inhibitor (MAPKi) contrasts; matched SKMEL5 dynamic K-*ε*-GG Ub |
| Bernhardt pulsed-SILAC [18] | PXD054097 | Melanoma Ma-Mel-63a, UKE-Mel-105b, sensitive SK-Mel-28 wt & double-resistant SK-Mel-28 dr | Lysate-IP pulsed-SILAC HLA-I (28 pulse-labeled entries); Ma-Mel-63a proteome | 10 paired contrasts; Mock Heavy/Medium controls; SK-Mel-28 (same line as SKMEL28) shares 0 four-digit HLA alleles with training lines |
| **B. Independent external validation cohorts evaluated with fixed decoder parameters (**2 **cohorts)** |  |  |  |  |
| Carré IFN-*α* *β*-cell [34] | PXD045265, PXD045211 | Human ECN90 pancreatic *β*-cells ± IFN-*α* (*n* = 4 reps); primary islets (IFN-*α* only) | Label-free Orbitrap HLA-I (replicate freq., presence, precursor intensity) | Tests type-I IFN specificity & HLA-B expansion in non-malignant *β*-cells |
| Aranha HAP1 APPM-KO [44] | PXD085470, PXD085506 | Isogenic HAP1 WT, *ERAP1*-KO, *TAP1*-KO, *TAP2*-KO ± IFN-*γ* (*n* = 3 bio. reps/arm) | Label-free HLA-I MS (PXD085470) + matched DIA proteome (PXD085506) | Crosses IFN-*γ* stimulation with causal ERAP1 and TAP1/2 loss |

Finally, we ground these distributional shifts in vivo and quantify their consequence for immunotherapy target selection. Across six-omic primary lung adenocarcinomas [45], we show that HLA-I presentation tracks cytosolic K-*ε*-GG ubiquitylation while endogenous APPM and ERAP1 levels track repertoire breadth and within-allele peptide length in vivo. Across inflammatory cohorts and an 11-gene isogenic CRISPR APPM knockout atlas [25], we dissect how absolute (linear-scale) HLA-B heavy-chain gain, immunoproteasome cleavage, opposing ERAP1 versus tapasin length rulers, and TAP-independent cleaved signal-peptide routing shape surface remodeling and confound naive pathway enrichment. Because inflammatory remodeling causes extensive baseline peptide attrition, we conclude by benchmarking pre-treatment predictors of post-IFN-*γ* antigen persistence across 6,998 baseline ligand observations, separating absolute baseline surface occupancy from durability predicted by MHC binding affinity and HLA-B locus context.

## Results

### Single-peptide decoupling and stromal HLA-I admixture mandate paired baselines

We first tested whether whole-cell protein changes predict individual HLA-I peptide responses across eight perturbation contrasts, and then compared single-snapshot versus paired within-donor decoding in colorectal organoids and primary medulloblastoma biopsies (Figure 1). For peptides detected in both control and treated arms (*n* = 1,281–2,054 surviving peptides per contrast), we regressed peptide Δ log_2_ Pep on parent-protein Δ log_2_ Prot by ordinary least squares (OLS) with replicate-noise disattenuation (Figure 1D; Supplementary Tables S7 and S16). Across eight paired contrasts—six under IFN-*γ* (three Bathini colorectal PDOs [13], Chong ovarian UWB1.289 [43], and 24 h and 72 h pulsed-SILAC Ma-Mel-63a melanoma [18]) plus TGF-*β*-treated A375 melanoma [13] and binimetinib-treated SKMEL5 melanoma [16]—parent-protein fold changes explained only 0.4%–15.6% of surviving peptide variance. Accounting for replicate measurement noise kept linear-regression variance explained low at 1.2%–17.8% (STAR Methods; Figure S1A; Supplementary Table S1). Sibling peptides cut from the exact same protein also diverged sharply after cytokine stimulation. Across the six IFN-*γ* contrasts, 26.7%–66.7% of multi-ligand proteins showed *>* 2-fold divergence between extreme sibling peptides from the same protein. Across the four IFN-*γ* contrasts with biological replicates (three Bathini PDOs and Chong UWB1.289; Astral DDA/DIA and label-free Orbitrap), this within-protein splitting exceeded multiplicity-matched replicate-noise expectations by 2.5–13.2-fold (Figure 1D; Figure S1B). By contrast, TGF-*β* in A375 cells (18.1%) and MEK blockade in SKMEL5 cells (3.7%) produced far less within-gene splitting (Supplementary Table S1). Conditioning on exact donor four-digit HLA-I allele assignments (≤ 500 nM MHCflurry or deposited allele calls; Supplementary Table S18) confirmed that this decoupling persists inside individual HLA allotypes: adding exact four-digit allele fixed effects kept partial parent-protein *R*^2^ low across all eight contrasts (0.35%–17.61%), and same-gene, same-exact-allele peptide pairs still diverged by *>* 2-fold far above replicate-noise expectations in ITO57T (44.4% of 171 pairs vs. 7.1% replicate noise; top-half baseline abundance 35.2% vs. 2.1%), UWB1.289 (46.5% of 316 pairs vs. 4.2% noise; top-half abundance 51.0% vs. 3.5%), and pulsed-SILAC Ma-Mel-63a (47.7% at 24 h and 51.6% at 72 h), whereas TGF-*β*-treated A375 (10.4% vs. 11.8% noise) and MEKi-treated SKMEL5 (2.5%) remained at baseline noise.

**Figure 1.**
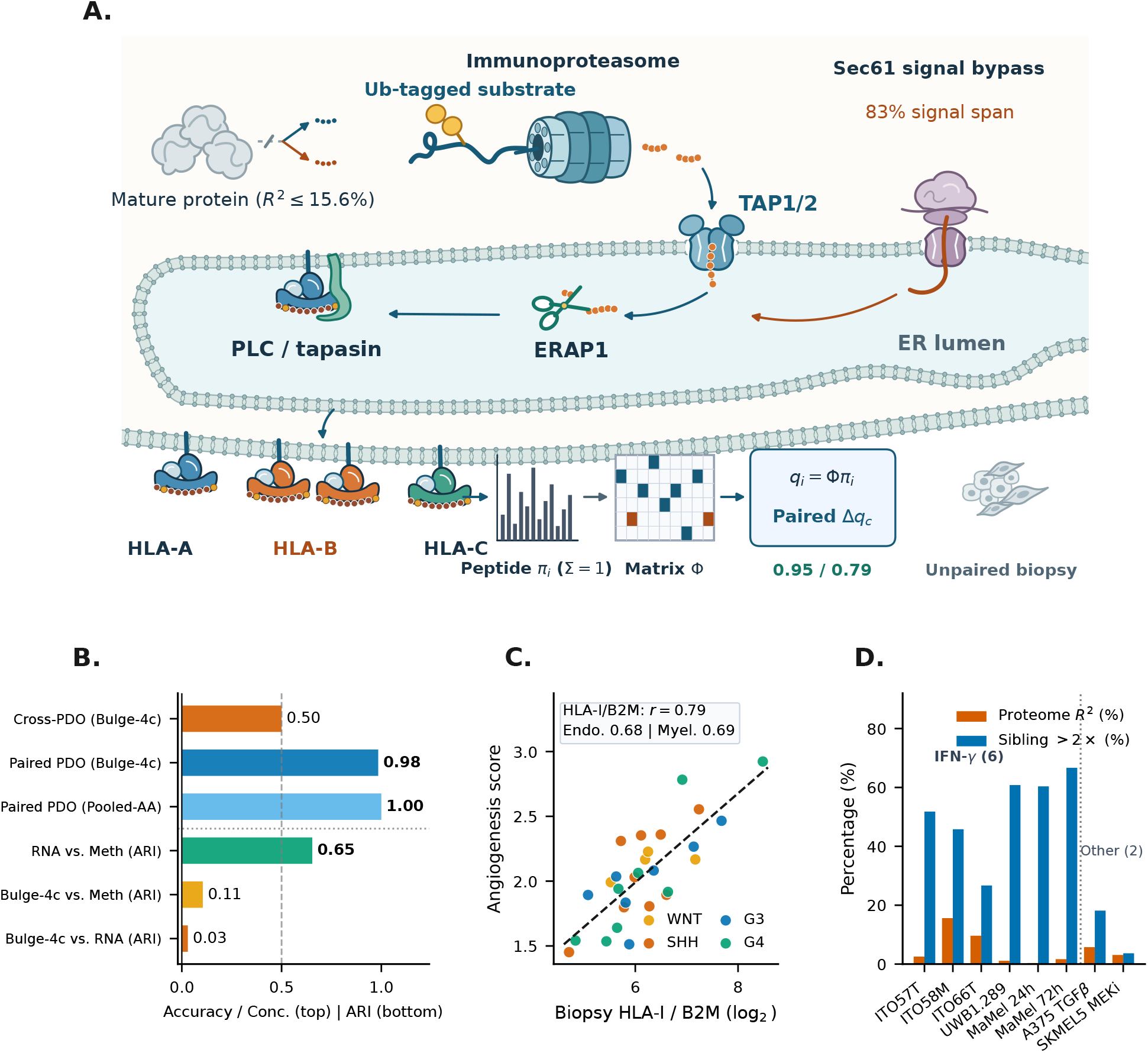
Decoupling of pointwise HLA-I peptide dynamics from parent-protein abundance and requirement for paired donor baselines. **A.** Subcellular antigen-processing and inverse encoding schematic contrasting weak mature-protein tracking (*R*^2^ ≤ 15.6%) against ubiquitylated substrate cleavage by the immunoproteasome, ER entry via TAP1/2 or Sec61 signal-peptide bypass (83% curated signal-span retention under *TAP2* knockout), ERAP1 trimming, tapasin/PLC loading onto HLA-A (blue), HLA-B (orange), and HLA-C (green), and the inverse sequence pipeline mapping normalized MS peptide shares (*π_s_*) through a binary positional indicator matrix (Φ, 9 × 20) to repertoire motifs (*q_s_* = Φ*π_s_*) and paired shifts (Δ*q_c_*; leave-one-lineage-out [LOLO] 0.95 / strict *I* = *L* leave-one-study-out [LOSO] 0.79) versus unpaired biopsy stromal admixture. **B.** Same-era 2018 colorectal PDO (IFN-*γ* vs. trametinib; *n* = 34 biological observations) [42] single-sample fixed-parameter Bulge-4c (P4–P7) balanced accuracy (0.500; all 11 nested representations in Table S12) versus within-organoid paired concordance (0.984 Bulge-4c, 1.000 Pooled-AA), alongside unsupervised *k* = 4 cluster agreement (Adjusted Rand Index, ARI) in *N* = 28 primary medulloblastomas [41]: RNA vs. methylation (0.654, BH *q* = 0.013), Bulge-4c vs. methylation (0.105, BH *q* = 0.344), and Bulge-4c vs. RNA (0.030, BH *q* = 0.626). **C.** Association between bulk RNA *Hallmark Angiogenesis* score and biopsy *HLA-A/B/C/B2M* expression across *N* = 28 medulloblastomas colored by methylation subgroup (*r* = 0.787, *P* = 6.61 × 10^−7^), with endothelial (*r* = 0.685) and myeloid (*r* = 0.688) marker correlations annotated (partial correlation between cross-validated peptide-predicted angiogenesis scores and bulk angiogenesis mRNA drops to *r* = 0.239, *P* = 0.284 after conditioning on subgroup, HLA-I/B2M, and stromal markers). **D.** Percentage of surviving peptide log fold-change variance explained by parent-protein log fold change (*R*^2^, vermilion) versus percentage of multi-ligand parent genes (≥ 2 surviving peptides) exhibiting *>* 2-fold sibling-peptide divergence (blue) across all eight paired contrasts (six IFN-*γ* contrasts including Ma-Mel-63a 24 h and 72 h, A375 TGF-*β*, and SKMEL5 MEKi; within-exact-4-digit-HLA-allele partial *R*^2^ and pair-level divergence controls in Supplementary Table S18).

Because individual peptides decouple from mature parent proteins, we next asked whether the collective amino-acid composition of presented 9-mer peptides can decode intracellular states across donors—either from single unpaired snapshots or from within-donor paired shifts (complete symbol glossary and task specifications in Supplementary Tables S15–S16). For each biological sample *s*, we normalize all detected 9-mer MS intensities to sum to 100% (*π_s_*), removing global yield differences, project *π_s_* through a sequence-only feature matrix Φ to form repertoire summary *q_s_* = Φ*π_s_*, and compute paired within-donor shifts Δ*q_c_*= *q_c,_*_1_ − *q_c,_*_0_ so that static donor HLA differences cancel out (Figure 1A; STAR Methods). We first classified IFN-*γ* versus trametinib in colorectal organoids using leave-one-organoid-out validation across *n* = 34 biological observations from four PDOs, restricted to same-era 2018 acquisitions to avoid a 2017-versus-2018 batch split [42] (STAR Methods). Single unpaired snapshots using central TCR-bulge four-class physicochemical pairs across P4–P7 (Bulge-4c) achieved 50.0% fixed-parameter balanced accuracy (59.4% with inner cross-validation; 40.3%–71.9% across all 11 tested representations; Supplementary Table S12). By contrast, ranking held-out classifier scores for IFN-*γ* against trametinib replicates within the same organoid (canceling organoid baselines) raised pairwise concordance to 98.4% (0.984) for Bulge-4c and 100% (1.000) for position-pooled 20-amino-acid composition (Pooled-AA; Figure 1B).

Primary human brain tumors exposed the same baseline-free ceiling in vivo. Across *N* = 28 unpaired primary medulloblastoma biopsies [41] (*k* = 4 unsupervised clustering evaluated by Adjusted Rand Index [ARI] and nested leave-one-patient-out ridge regression for proliferation), transcriptome clustering recovered DNA-methylation subgroups (ARI = 0.654, Figure 1B), whereas unpaired Bulge-4c HLA-I compositions showed weak agreement with both transcriptome (ARI = 0.030) and methylation clusters (ARI = 0.105). Extending this single-biopsy benchmark across all six sequence and annotation representation families (nuisance, bulge chemistry, anchor, full 9-mer, sequence-identity, and parent-gene features; Table 2A) confirmed near-baseline error ratios for predicting bulk proliferation scores (mean squared error [MSE] ratio 0.991–1.008 relative to molecular-subgroup means). Moreover, bulk tumor microenvironment admixture directly confounded single-biopsy HLA-I readouts: vascular and myeloid stromal markers tracked bulk *Hallmark Angiogenesis* mRNA alongside biopsy *HLA-A/B/C/B2M* expression (*r* = 0.787 for HLA-I/B2M, *r* = 0.688 for myeloid markers; Figure 1C). Accordingly, when we trained a leave-one-patient-out ridge model to predict bulk angiogenesis mRNA from HLA-I peptide profiles, the correlation dropped from *r* = 0.359 to partial *r* = 0.239 after adjusting for methylation subgroup, HLA-I/B2M, and endothelial and myeloid markers. Together, these observations show why single-snapshot decoding is severely limited by donor HLA polymorphism and stromal admixture, whereas within-donor pairing recovers strong treatment separation.

**Table 2.** Cross-lineage and strict cross-study perturbation transfer and zero-HLA-overlap melanoma drug-resistance discrimination across sequence representations. Representation families (with pipeline identifiers in parentheses): R0, peptide yield, depth, and length nuisance features (plus K/R/L share in Panel B); R1 (Bulge-4c; Coarse96), central bulge P4–P7 4-class physicochemical pair frequencies (66 affine dimensions); R2c (Anchors P2, P9; Anchor40), primary HLA anchor residue marginals (40 features; using Pooled-AA in Velz); R2 (Full P1–P9; PosAA180), full 9-mer positional motif (9 × 20 database and 9 × 19 MS-isobaric *I* = *L* harmonized); R3, RBF kernel on full 9-mer motif; R4 (Seq-ID), exact 9-mer sequence identity; R5 (Gene-Share), parent-gene share; and R5b, fixed 8-gene melanoma differentiation antigen (MDA) share.

| **A. Representation families across single-biopsy medulloblastomas (***N* = 28**) vs. paired shifts (**35 **contrasts,** 16 **lineages,** 5 **studies)** |  |  |  |  |
| **Representation (residue positions)** | **Velz prolif. ratio**<sup>*a*</sup> | **Newey paired conc.** | **16-lin. LOLO AUROC** | **Strict LOSO AUROC** |
|---|---|---|---|---|
| Yield, depth & length nuisance (R0) | 1.000 | 0.938 | 0.708 | 0.672 |
| Bulge-4c, P4–P7 pairs (R1; dim. 66) | 0.994 | 0.984 (0.979 pres.) | 0.724 | 0.448 |
| Anchors (P2, P9) (R2c) | 1.002<sup>*a*</sup> | 0.896 | 0.936 (0.948 *I* = *L*) | 0.588 (0.560 *I* = *L*) |
| Full (P1–P9), 20-AA (R2) | 1.008 | 0.938 | **0.948** | 0.756 |
| Full (P1–P9), *I* = *L* (R2) | — | — | 0.916 | **0.788** |
| Nonlinear RBF kernel on P1–P9 motif (R3) | 0.998 | 0.794 | — | — |
| Seq-ID, exact 9-mer identity (*π<sub>s</sub>*, R4) | 0.991 | 0.909 | 0.732 (0.832 *I* = *L*) | 0.628 (0.660 *I* = *L*) |
| Gene-Share, parent-gene share (R5) | 0.994 | 0.750 | 0.688 | 0.776 |
| **B. Zero-HLA-overlap MAPK-inhibitor case study (Ma-Mel-63a + UKE-Mel-105b** → 1 **SK-Mel-28 wt/dr pair,** 8 **runs)** |  |  |  |  |
| **Decoder / comparator** | **8-run AUROC** | **1-sided** *P* **(**$\binom{8}{2}$**)** | **Drug wt/dr conc.** | **TMT→pSILAC (**8**/**14**)**<sup>*b*</sup> |
| Drug exposure + time covariate | 0.833 | 0.179 | 0.500 (tie) | — |
| Yield + K/R/L residue-share nuisance (R0) | 0.500 | 0.571 | 0.500 | — |
| Bulge-4c, P4–P7 pairs (R1) | 0.250 | 0.857 | 0.500 | 0.583 / 0.479 (0.50 wt/dr) |
| Anchors (P2, P9) (R2c) | 0.667 | 0.321 | 0.250 | — |
| Seq-ID, exact 9-mer identity (R4) | 0.333 | 0.786 | 0.000 | — |
| Full (P1–P9) (20-AA / *I* = *L* / unseen) | **1.000** | **0.0357** | **1.000** | 0.667 / 0.417 (0.50 wt/dr) |
| Melanoma differentiation antigen share (R5b) | **1.000** | **0.0357** | **1.000** | **1.000** / **0.917** (**1.00** wt/dr) |

<sup>*a*</sup>Mean-squared-error ratio relative to molecular-subgroup mean baseline (0.994–1.049 using full deposited v2023.2 E2F + G2M Hallmarks, *k* = 4 balanced accuracy 0.212–0.398); the Anchors (P2, P9) cell in Velz reports Pooled-AA composition across 7,901 mapped source proteins.
<sup>*b*</sup>Cross-platform challenge trained on Stopfer MEKi TMT positives (*n* = 11) plus Ma-Mel-63a/UKE-Mel-105b pulsed-SILAC Mock controls (*n* = 8; *n* = 19 total, where platform covaries with class in training) and evaluated on unseen SK-Mel-28 pulsed-SILAC runs (*n* = 8) and all 14 non-training Bernhardt entries (with drug-treated wt-vs.-dr concordance in parentheses); R5b uses the fixed 8-gene MDA share score (+3.35 vs. +0.59 percentage-point gains in wt vs. dr). On SK-Mel-28, time-matched mock-adjusted Full (P1–P9) difference-in-differences are +9.860 (24 h) and +7.878 (72 h) in database coding (+10.182 and +7.761 under *I* = *L*).

### Paired 9-mer compositional shifts decode signaling perturbations across genotypes via motif remodeling and locus reallocation

We next tested paired 9-mer shift decoding across 35 contrasts from 16 lineages and five studies, decomposed cross-genotype transfer into locus reallocation versus within-locus motif remodeling, mapped positional sensitivity across P1–P9, and validated frozen decoders on two external cohorts and zero-HLA-overlap melanoma drug resistance. Each observation *c* in the 35-contrast benchmark is one treated-minus-matched-control shift (*x_c_* = Δ*q_c_*) within a single lineage, with binary label *y_c_*= 1 for IFN-*γ* (10 contrasts) versus *y_c_*= 0 for MAPK-inhibitor (MAPKi) blockade (25 contrasts across Newey, Bathini, Chong, Stopfer MEKi, and Bernhardt [13, 16, 18, 42, 43]), classified using *L*_2_-regularized logistic regression and evaluated by pooled out-of-fold AUROC (Figure 2A–B; Figure 3A; Table 2A; Supplementary Tables S15–S16). Our primary representation, Full (P1–P9), summarizes each sample by its repertoire-wide 9 × 20 positional amino-acid frequency matrix across peptide positions P1 through P9 (180 features, or 9 × 19 = 171 after merging mass-spectrometrically isobaric structural isomers isoleucine and leucine, *I* = *L*), computed strictly from peptide sequences without donor HLA genotypes or gene annotations. Under 16-fold leave-one-lineage-out (LOLO) validation, Full (P1–P9) shifts reached AUROC = 0.948 in 20-AA database coding (correctly ordering 11 of 12 within-lineage IFN-*γ*-versus-MAPKi treatment pairs across lineages profiled under both treatments) and 0.916 under *I* = *L* harmonization (ordering 12 of 12 pairs; Figure 2A). Under strict five-fold leave-one-study-out (LOSO) validation that simultaneously purges any overlapping lineage from training, Full (P1–P9) shifts maintained pooled out-of-fold AUROC = 0.756 in database coding and rose to AUROC = 0.788 under canonical *I* = *L* harmonization (1.000 within Bernhardt and 0.500 within Newey across the two studies containing both treatment classes). Under strict LOSO, this genotype-blind Full (P1–P9) decoder (0.788) exceeded parent-gene shares (Gene-Share, 0.776), exact 9-mer sequence identity (Seq-ID, 0.660 harmonized; 0.628 database), and Bulge-4c (0.448). While primary HLA anchors alone—Anchors (P2, P9)—matched Full (P1–P9) in LOLO (0.948 harmonized), their strict cross-study transfer fell to 0.560 (0.588 database), confirming that full P1–P9 positional profiles are required for cross-study generalization (Figure 2A; Table 2A).

**Figure 2.**
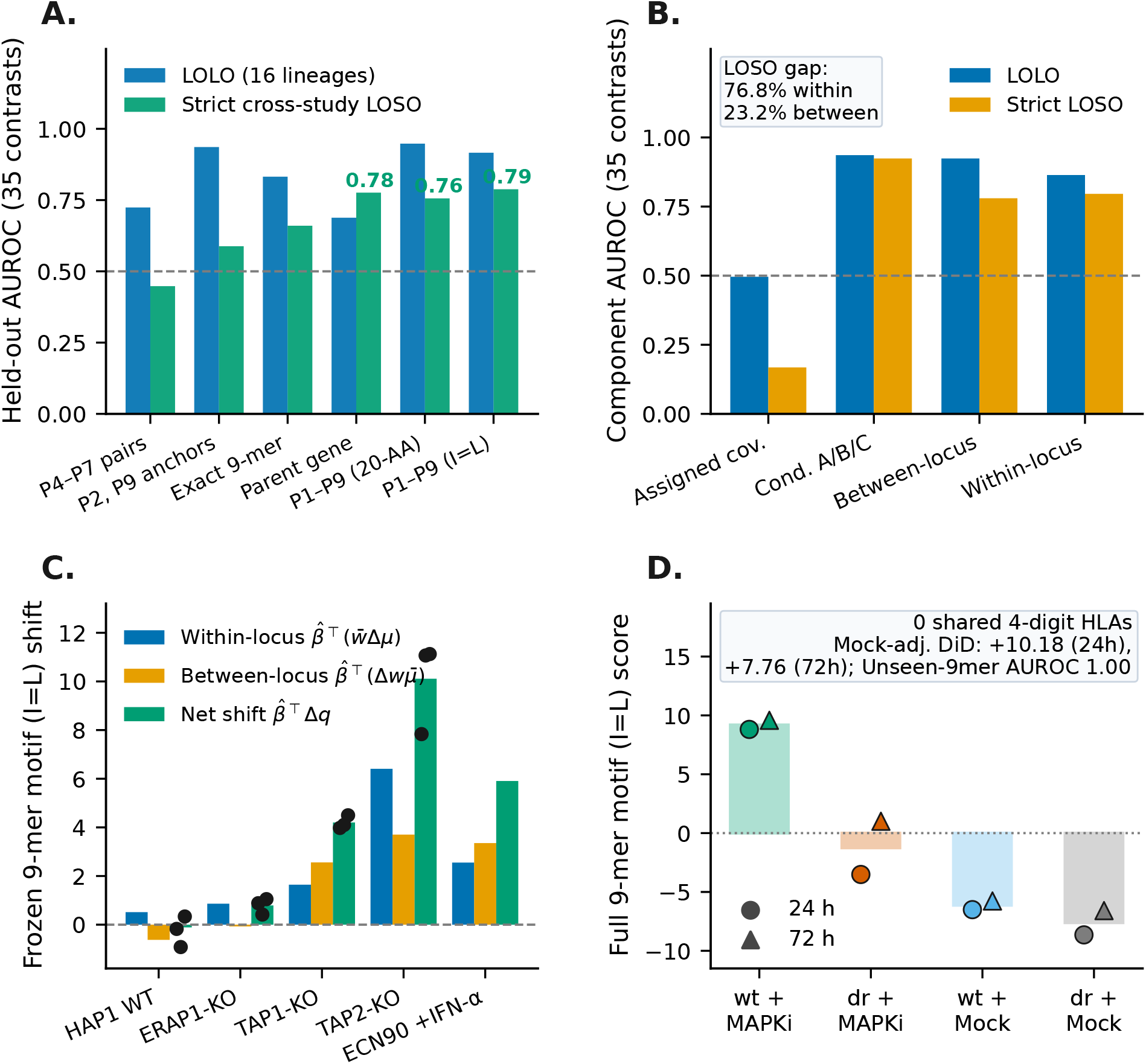
Cross-study perturbation decoding, exact locus-versus-motif decomposition, independent external validation, and zero-HLA-overlap melanoma resistance. **A.** Held-out AUROC across all 35 paired contrasts (16 lineages, 5 studies) comparing leave-one-lineage-out (LOLO, blue) and strict study-and-lineage-disjoint (LOSO, green) transfer across sequence and annotation summaries: Bulge-4c (P4–P7 pairs), Anchors (P2, P9), Seq-ID (exact 9-mer), Gene-Share (0.776 LOSO), Full (P1–P9, 20-AA database; 0.948 LOLO / 0.756 LOSO), and MS-isobaric Full (P1–P9, *I* = *L*; 0.916 LOLO / 0.788 LOSO). **B.** Exact symmetric Kitagawa–Oaxaca decomposition across all 35 contrasts (post hoc donor-allele MHCflurry ≤ 500 nM locus assignment, where *w_ℓt_* and *µ_ℓt_* denote locus-group mass and conditional mean features, STAR Methods): standalone refitted assigned coverage (1 df; 0.496 LOLO, 0.168 LOSO) and conditional HLA-A/B/C allocation given assigned (2 df; 0.936 LOLO, 0.924 LOSO), alongside projection of the frozen outer-fold Full (P1–P9, *I* = *L*) decoders (*β̂*) onto between-locus reallocation (0.924 LOLO, 0.780 LOSO; 23.2% of strict LOSO linear gap) and within-locus motif remodeling (0.864 LOLO, 0.796 LOSO; 76.8% of strict LOSO linear gap). **C.** Independent external validation with parameters fixed from the 35-contrast benchmark across isogenic HAP1 WT, *ERAP1* -KO, *TAP1* -KO, and *TAP2* -KO cells *±* IFN-*γ* (Aranha et al. [44]; *n* = 3 biological replicates shown as black points) and ECN90 human pancreatic *β*-cells *±* IFN-*α* (Carré et al. [34]), decomposing intercept-free linear shifts (*β̂*^T^Δ*q*, green; classification scores add frozen intercept *b* = *−*1.049 in Table S11B) into within-locus (*β̂*^T^(*w̄*Δ*µ*), blue) and between-locus (*β̂*^T^(Δ*wµ̄*), gold) components. **D.** Out-of-lineage Full (P1–P9, *I* = *L*) MAPK-inhibition response scores across all eight pulsed-SILAC runs of one parental/resistant SK-Mel-28 pair (sensitive wt vs. double-resistant dr under vemurafenib+cobimetinib or Mock DMSO at 24 h and 72 h) [18], trained strictly on Ma-Mel-63a and UKE-Mel-105b (0 shared four-digit HLA alleles; mock-adjusted *I* = *L* difference-in-differences +10.18 at 24 h and +7.76 at 72 h, database coding +9.86 and +7.88; AUROC = 1.000 after removing all 877 training-shared *I* = *L* 9-mers).

**Figure 3.**
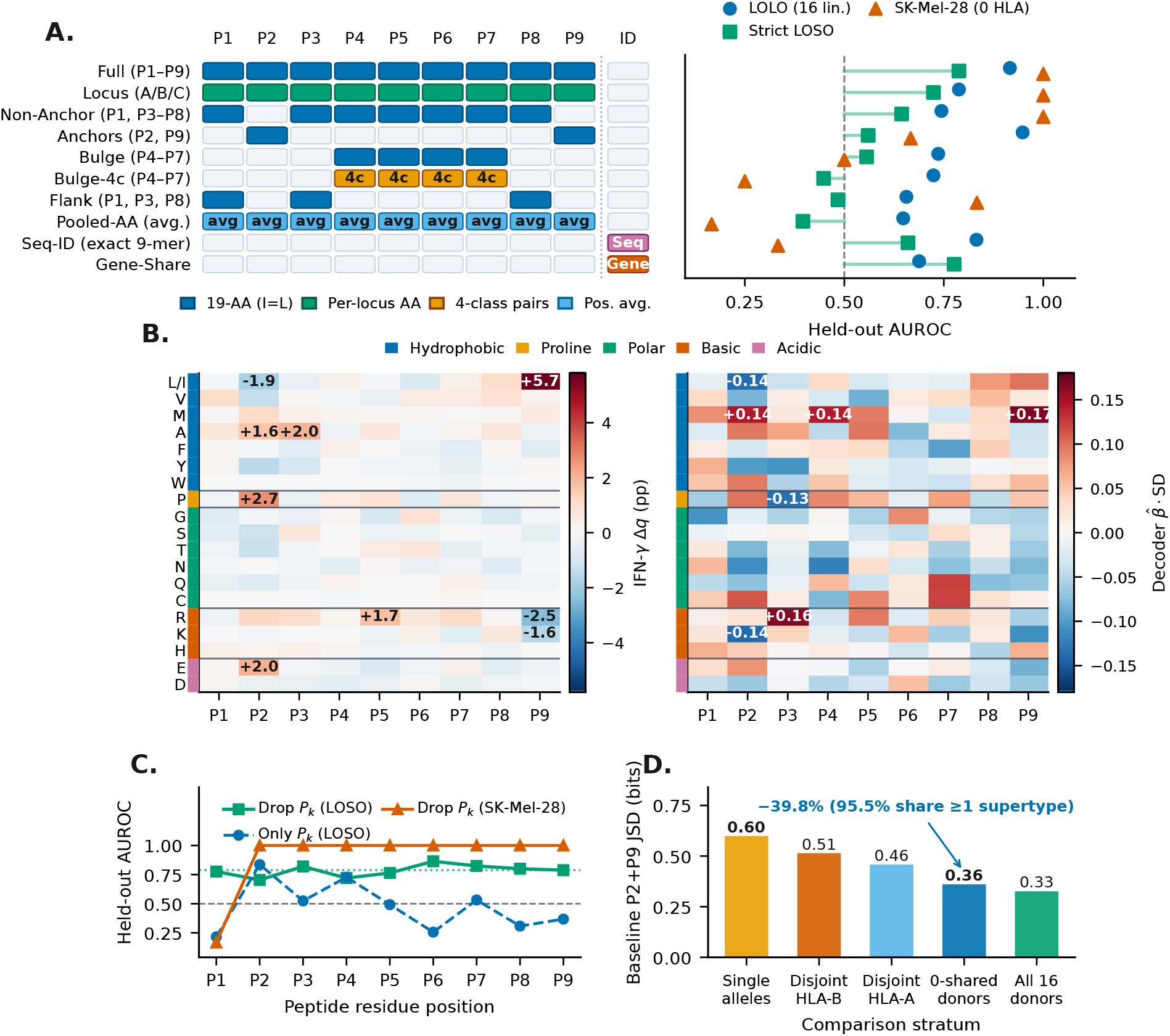
Positional anatomy of 9-mer sequence representations, 19 × 9 shift and decoder heatmaps, per-position ablations, and multi-allele supertype convergence. **A.** Visual map of residue positions (P1–P9) and sequence/gene identifiers used by each representation (left) aligned with held-out AUROC across 16-lineage LOLO (blue circles), strict study-disjoint LOSO (green squares), and zero-HLA-overlap SK-Mel-28 drug resistance (vermilion triangles; right). **B.** Aligned 19 × 9 chemistry-grouped diverging heatmaps (*I* = *L* coding; hydrophobic, proline, polar, basic, acidic color strip on left) displaying mean paired compositional shifts (Δ*q*, percentage points) across 10 IFN-*γ* contrasts (left; numeric callouts for *|*Δ*q| ≥* 1.55 pp) and standardized linear weights (*β̂ ·* SD(Δ*q*)) of the frozen 35-contrast Full (P1–P9, *I* = *L*) decoder (right; callouts for *|β̂ ·* SD*| ≥* 0.132; MAPKi and within-locus HLA-A/B/C heatmaps in Figure S6). **C.** Per-position leave-one-position-out (Drop *P_k_* ) and single-position (Only *P_k_* ) AUROC profiles across P1–P9 under strict cross-study LOSO and zero-HLA SK-Mel-28 evaluation (dotted green line marks full P1–P9 LOSO 0.788). **D.** Pairwise baseline P2+P9 anchor Jensen–Shannon divergence (JSD, bits) contracting monotonically from 703 distinct single four-digit HLA allele pairs (0.599 bits) through disjoint HLA-B (0.514) and HLA-A (0.458) locus pairs to 66 donor pairs sharing zero four-digit HLA alleles (0.360 bits, *−*39.8%; 95.5% share ≥ 1 canonical HLA supertype) and all 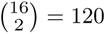 donor pairs (0.326 bits).

Although our inverse Full (P1–P9) decoder uses no HLA typing, standard pan-HLA-I immunopeptidomics pools HLA-A, HLA-B, and HLA-C ligands into a single eluate. To diagnose post hoc how much of the decoder’s cross-genotype separation stems from shifting HLA-A/B/C locus shares versus motif remodeling within fixed loci, we scored every 9-mer against each donor’s published four-digit HLA-A, HLA-B, and HLA-C alleles using pan-allele MHCflurry [4], assigning peptides with predicted IC_50_ ≤ 500 nM to their highest-affinity donor locus while retaining weaker peptides (*>* 500 nM, 3.2% mean baseline mass; 11.6% in HLA-C vs. 1.6% in HLA-A, Supplementary Table S14B) explicitly in an Unassigned group (STAR Methods). Projecting the identical frozen *I* = *L* outer-fold decoders (*β̂*, without refitting) onto the exact symmetric Kitagawa–Oaxaca decomposition (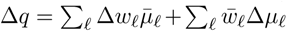, where *w_ℓ_* is the mass share of locus group *ℓ* and *µ_ℓ_* is its conditional motif) across all 35 contrasts showed that LOLO mean linear class separation split nearly evenly between locus reallocation (51.8%, projected AUROC = 0.924) and within-locus motif remodeling (48.2%, projected AUROC = 0.864; Figure 2B; Supplementary Table S11). Under strict cross-study LOSO, however, 76.8% of the frozen *I* = *L* linear class gap came from within-locus motif remodeling (projected AUROC = 0.796, led in projected linear gap by within-HLA-B shifts; 75.3% under soft inverse-IC_50_ multi-locus weighting), while 23.2% came from between-locus reallocation (projected AUROC = 0.780). In a separate refitted benchmark requiring donor HLA genotypes, the shift in assigned-peptide fraction (1 df) carried no cross-study signal (LOLO = 0.496, LOSO = 0.168), whereas shifts in relative HLA-A/B/C shares among assigned peptides (2 df) achieved LOLO = 0.936 and strict LOSO = 0.924 (Figure 2B; confirmed on the 20 contrasts with author-assigned donor HLA alleles in Figure S5C). Conversely, in the zero-HLA-overlap SK-Mel-28 drug-resistance test detailed below—where vemurafenib+cobimetinib barely shifts HLA-B share relative to mock in sensitive cells (−0.01 to −0.02 percentage points)—that identical 2-df locus-share model drops to chance on drug-treated sensitive-versus-resistant discrimination (AUROC = 0.500 across the four drug-treated runs; 0.833 across all eight runs), whereas genotype-blind Full (P1–P9) achieves 1.000 on both four-run and eight-run tests and fixed-locus Within-HLA-A motif shifts reach 1.000 across the four drug-treated runs (0.917 across all eight runs; Supplementary Table S14A). Across the 35-contrast benchmark, diffuse repertoire remodeling also underpinned transfer: removing all peptides from the top 10% of source genes by presentation share preserved LOLO AUROC = 0.860, whereas the single top training-fold peptide was absent in 97% (34 of 35) of held-out contrasts (AUROC = 0.252; Figure S5A–B).

Mapping each representation onto peptide positions P1–P9 and running systematic positional ablations clarified why every segment of the 9-mer contributes across distinct transfer regimes (Figure 3A–C; Supplementary Table S14). Averaging amino-acid frequencies without positional order (Pooled-AA, 0.396 LOSO) or restricting to central bulge amino-acid frequencies (Bulge-AA, P4–P7, 0.556 LOSO), flanking trimming and secondary-groove positions (Flank P1, P3, P8, 0.484 LOSO), or primary anchors (Anchors P2, P9, 0.560 LOSO; 0.667 on SK-Mel-28) each failed at least one cross-genotype test, whereas only Full (P1–P9) succeeded across all three benchmarks simultaneously (0.916 LOLO, 0.788 LOSO, 1.000 SK-Mel-28; Figure 3A). Fitting three separate locus-stratified 9 × 19 motifs for HLA-A, HLA-B, and HLA-C (Locus A/B/C, 513 features, 0.724 LOSO) also trailed the compact genotype-blind Full (P1–P9) motif (0.788 LOSO), and locus-stratified central-bulge ablations confirmed that mass-weighted 3 × Bulge-4c models derive 77.1% of their cross-study gain above chance from locus-share shifts Δ*w_ℓ_* rather than unweighted within-locus bulge remodeling (Supplementary Table S19). Aligned 19 × 9 chemistry-grouped diverging heatmaps revealed the exact residue fingerprint learned by this sensor (Figure 3B; Figure S6): relative to matched controls, IFN-*γ* expanded canonical HLA-B P2 anchors (P + 2.67, E + 2.03, A + 1.60 percentage points) while depleting HLA-A anchors (L/I − 1.88, Y − 1.50), shifted P9 sharply toward immunoproteasome-favored aliphatic/methionine C-termini (L/I + 5.69, M + 0.58) and away from basic C-termini (R − 2.48, K − 1.61), and remodeled internal P3–P8 composition even within individual HLA-A, HLA-B, and HLA-C sub-repertoires (Figure S6B–D). Dropping primary anchor P2 (0.788 → 0.704) or leading bulge position P4 (0.788 → 0.720) reduced cross-study IFN-*γ*-versus-MAPKi transfer most, whereas dropping N-terminal ERAP1 trimming position P1 collapsed zero-HLA SK-Mel-28 MAPK-resistance discrimination (1.000 → 0.167; Figure 3C). Baseline repertoire geometry explained why P2 shifts partially generalize even across disjoint four-digit genotypes: pooling each donor’s expressed HLA-A/B/C alleles contracted pairwise baseline P2+P9 anchor Jensen–Shannon divergence across 66 zero-shared-allele donor pairs by 39.8% relative to 703 single four-digit allele pairs (0.360 vs. 0.599 bits, with 95.5% of disjoint donor pairs sharing at least one canonical HLA supertype [46]; Figure 3D).

We next tested whether our frozen 35-contrast *I* = *L* decoder (classification log-odds *β̂*^T^Δ*q* +*b* with intercept *b* = −1.049, whereas Figure 2C plots intercept-free linear shifts *β̂*^T^Δ*q*; Supplementary Table S11B) generalizes without refitting to two independent external studies probing cytokine specificity and causal processing perturbations. First, we evaluated non-malignant human ECN90 pancreatic *β*-cells stimulated with type-I interferon-*α* (Carré et al. [34], which deposited peptide detection frequencies and presence across 351 9-mers detected across control and IFN-*α* conditions alongside quantitative precursor intensities across 241 9-mers). Relative to untreated controls, IFN-*α* expanded HLA-B share by +26.4 percentage points (10.9% to 37.3% by replicate frequency) while reducing HLA-A share by −21.4 percentage points; quantitative precursor intensity showed a matching +30.3 percentage-point HLA-B gain (20.2% to 50.6%). Our frozen decoder yielded strongly positive classification log-odds across all three quantification modes: +4.857 (posterior probability 0.992) on replicate frequencies (56.8% between-locus and 43.2% within-locus), +4.465 (0.989) on presence, and +0.963 (0.724) on precursor intensities (Figure 2C). Type-I and type-II interferons therefore converge on a shared inflammatory immunopeptidome program. Second, we evaluated isogenic HAP1 wild-type, *ERAP1*-KO, *TAP1*-KO, and *TAP2*-KO cells stimulated with IFN-*γ* (Aranha et al. [44]; *n* = 3 biological replicates per genotype). Matched DIA proteomics confirmed intact intracellular IFN-*γ* induction across all four genotypes (*STAT1* +2.20–2.48, *PSMB9* +2.94–3.47, *Hallmark IFN-γ* +0.30–0.58 log_2_; Figure S5D). Within-locus 9-mer motif remodeling was positive in all three replicates of every genotype. Under the 35-contrast decoder, pooled classification log-odds were offset by high basal HLA-B share in wild-type HAP1 (35.2% vs. 14.3% discovery-cohort average; pooled classification log-odds −1.159 including intercept *b* = −1.049 and between-locus shift −0.624, versus positive intercept-free within-locus shift +0.514) and −0.258 in *ERAP1*-KO (within-locus +0.862 despite persistent length-trimming loss from 43.9% in WT to 40.7% 9-mers in *ERAP1*-KO), whereas removing training donors sharing HLA alleles with HAP1 eliminated negative baseline-allele weights and gave positive pooled scores in both WT (+0.261, positive in all 3 of 3 replicates) and *ERAP1*-KO (+0.151; Supplementary Table S11B). Meanwhile, untreated *TAP1*-KO and *TAP2*-KO cells started with elevated signal-peptide shares (11.2% and 18.1% curated signal spans vs. 1.25% in WT) and depleted HLA-B shares (18.6% and 4.8% vs. 35.2% in WT). IFN-*γ* expanded repertoire depth 5.0–7.4-fold relative to untreated knockouts, diluted signal-peptide share to 1.9% and 6.4%, and restored HLA-B in *TAP1*-KO (+16.9 percentage points) and HLA-C in *TAP2*-KO (+18.8 percentage points), yielding large positive pooled log-odds in both knockouts (*TAP1*-KO +3.154, probability 0.959; *TAP2*-KO +9.062, probability 1.000; positive in all 3 of 3 replicates; Figure 2C).

Finally, we tested a melanoma-trained sequence decoder on an eight-run drug-resistance case study from one parental/resistant SK-Mel-28 pair (sensitive wt vs. BRAFi/MEKi double-resistant dr under vemurafenib plus cobimetinib or Mock DMSO at 24 h and 72 h [18]). Under vemurafenib plus cobimetinib, sensitive cells extinguish phosphorylated ERK (pERK) while double-resistant cells sustain active pERK at 24 h and 72 h (Figure 2D; Table 2B). Training strictly on MAPKi-treated versus mock-DMSO runs in Ma-Mel-63a and UKE-Mel-105b (sharing zero four-digit HLA alleles with SK-Mel-28, while sharing canonical A03 and B44 supertypes; allele provenance in STAR Methods), Full (P1–P9) 9-mer motif shifts ranked both treated sensitive runs above all six resistant and mock runs (AUROC = 1.000; 88% [7 of 8] zero-threshold accuracy; exact rank probabilities in Table 2B). Subtracting time-matched mock differences preserved large sensitive-minus-resistant log-odds gaps (+10.18 at 24 h and +7.76 at 72 h under *I* = *L*; +9.86 and +7.88 in database coding). Moreover, removing all 877 training-shared *I* = *L* 9-mers preserved AUROC = 1.000 across both all eight runs and the four drug-exposed runs (Figure 2D). By contrast, peptide yield (0.500), Bulge-4c (0.250), Seq-ID (0.333), and Anchors (P2, P9) (0.667; treated wt-vs.-dr concordance 0.250) failed to separate treated sensitive from resistant runs. To test cross-platform transfer, training on Stopfer TMT MAPKi-treated runs (*n* = 11) [16] against Bernhardt pulsed-SILAC mock controls (*n* = 8, where MS platform covaries with class) attenuated genotype-blind Full (P1–P9) discrimination (0.667 on SK-Mel-28; 0.417 across 14 unseen Bernhardt runs), whereas our fixed eight-gene melanoma differentiation antigen share transferred cleanly across platforms (1.000 on SK-Mel-28; 0.917 across 14 unseen runs; Table 2B). Together, paired P1–P9 motif shifts transfer across labs, cytokines, processing knockouts, and completely disjoint four-digit HLA genotypes through coordinated within-locus motif remodeling, locus reallocation, and multi-allele supertype convergence.

### Primary human lung tumors link HLA-I presentation in vivo to cytosolic ubiquitylation and ERAP1 trimming

Because paired 9-mer shifts decode perturbations across genotypes through processing-channel remodeling rather than passive protein abundance, we next tested whether those same intracellular processing gears visibly track HLA-I presentation in vivo inside unperturbed human tumors. We tested these mechanisms across three levels in ten primary lung adenocarcinomas [45]: cross-gene post-translational modification (PTM) and compartment routing, within-gene across-patient peptide intensity tracking, and tumor-level APPM and ERAP1 capacity (Figure 4; Supplementary Tables S2 and S8). First, we modeled gene-level HLA-I and HLA-II peptide yields across 7,594 quantified proteins against molecular weight, lysine count, protein abundance, PTM sites, and UniProt Secretory/ER/Membrane localization. When adjusting for protein lysine count to control for tryptic K-*ε*-GG motif density, K-*ε*-GG ubiquitylation led all modifications for HLA-I (*β*_std_ = +0.199 vs. +0.089 for phosphorylation and −0.004 for acetylation in Supplementary Table S2; baseline model without lysine count in Figure 4A). Conversely, higher HLA-II than HLA-I slopes for acetylation (+0.167) and Secretory/ER/Membrane localization (+0.247) yielded negative lysine-adjusted HLA-I minus HLA-II differential estimates (*β*_std_ = −0.135 and −0.202; Supplementary Table S2; baseline −0.131 and −0.205 in Table S8A), consistent with cytosolic proteasomal versus vesicular endolysosomal routing.

**Figure 4.**
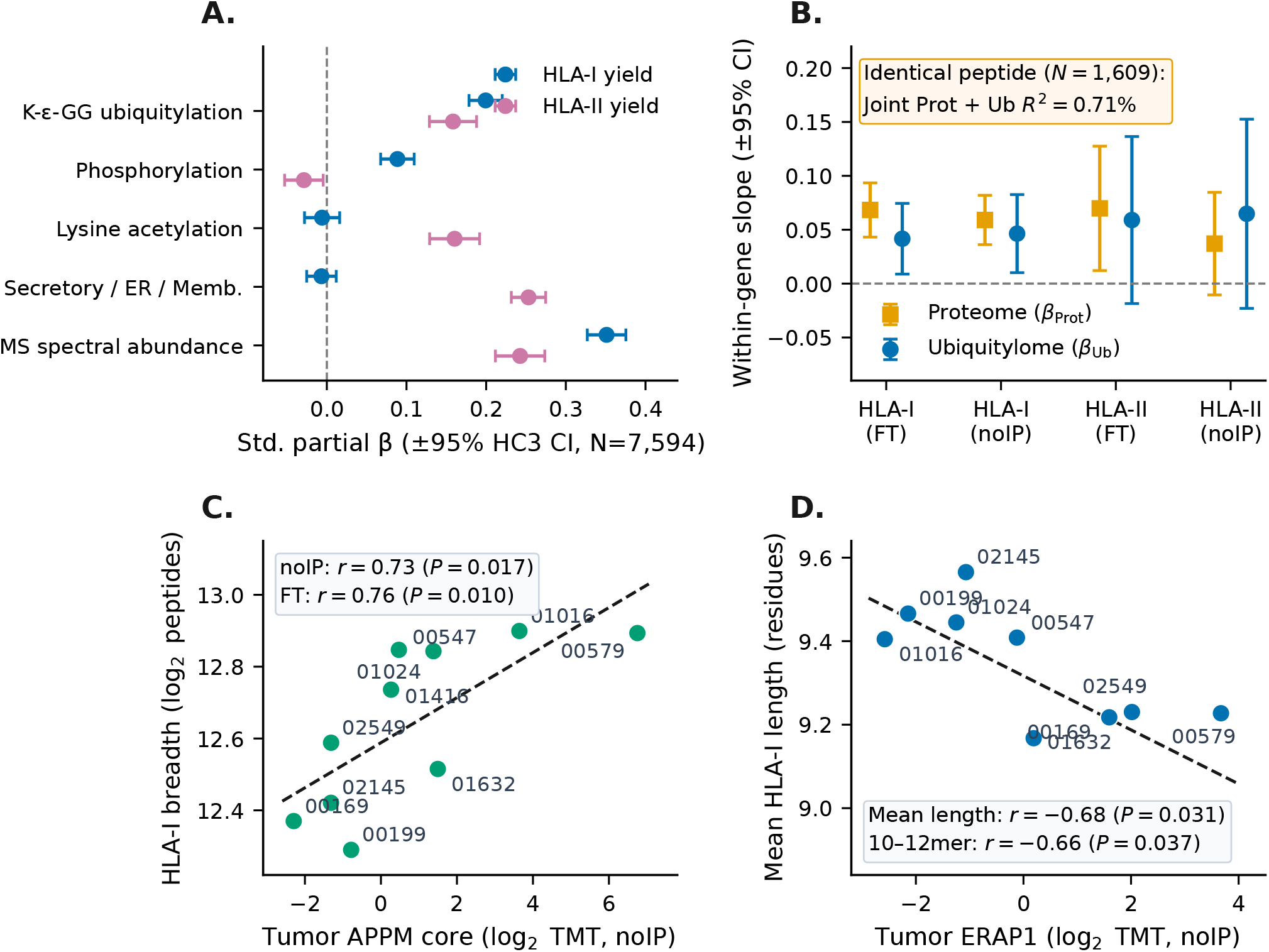
Multi-PTM compartment routing and in vivo antigen-processing machinery readout in primary human lung adenocarcinomas (Abelin MONTE six-omic cohort). **A.** Standardized partial regression coefficients (*β*_std_ *±* 95% HC3 CIs, baseline model without lysine count; lysine-adjusted estimates *β*_std_ = +0.199*, P* = 1.29 × 10^−76^ for HLA-I and differential routing *β*_std_ = +0.044*, P* = 1.38 × 10^−3^ in Table S2) for gene-level log_2_(1 + *N*_HLA-I_) (blue) and log_2_(1 + *N*_HLA-II_) (purple; 24,595 strict GENCODE v34 HLA-II observations) peptide yield across *N* = 7,594 quantified proteins. **B.** Within-gene across-patient demeaned regression slopes (*±*95% gene-clustered CIs) relating HLA-I peptide intensity to whole-cell proteome (*β*_Prot_, gold) and K-*ε*-GG ubiquitylation (*β*_Ub_, blue; *P* = 0.0122 in non-depleted noIP aliquots; exact two-way demeaned *β*_Ub_ = +0.0565, two-way clustered SE = 0.0168, small-cluster *t*_9_ *P* = 0.0085) in serial flow-through (FT) and independent non-depleted (noIP) tumor aliquots; inset reports joint *R*^2^ = 0.71% across 356 distinct peptides shared by ≥ 4 patients (*N* = 1,609 observations). **C.** Correlation between independent noIP tumor APPM core protein abundance (*HLA-A/B/C, TAP1/2, TAPBP*) and detected HLA-I repertoire breadth (log_2_ *N*_peptides_) across *N* = 10 LUAD tumors (*r* = +0.729*, P* = 0.0168 in noIP; *r* = +0.761*, P* = 0.0105 in FT). **D.** Inverse relationship between endogenous noIP tumor ERAP1 protein abundance and mean presented HLA-I peptide length (*r* = *−*0.678*, P* = 0.0311; within-exact-allele *r* = *−*0.745, exact 10! patient permutation *P* = 0.00233 in Figure S2A). Five-digit labels in Panels C and D denote individual CPTAC/MONTE primary tumor patient identifiers.

Comparing the same gene across patients in independent aliquots not subjected to serial HLA immunoprecipitation (noIP, avoiding antibody-depletion artifacts; *N* = 10,056 gene–patient observations across 1,816 genes) confirmed that higher tumor K-*ε*-GG ubiquitylation tracks elevated HLA-I peptide intensity beyond parent protein (*β*_Ub_ = +0.046; Figure 4B; Supplementary Table S8B). Controlling simultaneously for both gene-level and patient-level baselines across all 9,910 complete gene–patient observations profiled in both flow-through (FT) and noIP workflows preserved this positive ubiquitylation-associated yield (*β*_Ub_ = +0.0565, two-way clustered SE = 0.0168), which persisted under repeated-proteome measurement sensitivity checks (STAR Methods; Supplementary Table S8B). Because tryptic K-*ε*-GG remnants pool degradative K48 chains with signaling K63/mono-ubiquitin and Nedd8/ISG15 modifications, static protein and ubiquitylation levels at the single-peptide level (356 peptides shared by ≥ 4 patients; Figure 4B inset) jointly explained only 0.71% of variance. Similarly, regressing dynamic peptide shifts on MEKi-induced K-*ε*-GG ubiquitylation shifts (controlling for parent protein) in Stopfer SKMEL5 melanoma cells [16] yielded a non-significant negative slope (*β*_std_ = −0.196, gene-clustered *P* = 0.269; Supplementary Table S6A).

By contrast, endogenous tumor processing machinery tracked bulk HLA-I output closely across all ten tumors (Figure 4C–D; Supplementary Table S8C). Tumor APPM core abundance (*HLA-A/B/C, TAP1/2, TAPBP*) correlated strongly with HLA-I repertoire breadth (log_2_ detected peptides; *r* = +0.729 non-depleted; *r* = +0.761 flow-through), remaining stable in partial correlations adjusting for tumor purity or immune infiltration (*r* = +0.726 and +0.724; Supplementary Table S8C). Endogenous tumor ERAP1 abundance simultaneously correlated inversely with mean presented HLA-I peptide length (*r* = −0.678; Figure 4D). Demeaning peptide length and tumor ERAP1 within each of the 16 four-digit HLA-I allotypes shared by ≥ 2 patients (*N* = 35 allele–patient pairs) confirmed that higher ERAP1 accompanies shorter ligands (*r* = −0.745; Figure S2A; Supplementary Table S8C). Together, these primary tumor profiles link HLA-I immunopeptidome yield to cytosolic ubiquitylation, while showing that endogenous antigen-processing capacity and ERAP1 trimming track repertoire breadth and peptide length in vivo.

### HLA-B heavy-chain gain and immunoproteasome cleavage govern inflammatory repertoire remodeling

Building on these in vivo processing associations, we next dissected three inflammatory remodeling mechanisms across four independent immunopeptidomics platforms: absolute HLA-B heavy-chain intensity scaling, immunoproteasome C-terminal and bulge motif shifts, and detection-floor attrition (Figure 5; Figure S3; Supplementary Tables S3 and S9). Whole-cell proteomics explained why HLA-B presentation expands sharply in some genotypes yet stalls in others (Figure 5B–C; Figure S3A). In ITO58M organoids [13], IFN-*γ* produced a linear-scale HLA-B-to-HLA-A protein intensity-gain ratio of Δ*M*_B_*/*Δ*M*_A_ = 1.17×, driving a 2.97× expansion in de novo post-IFN-*γ* HLA-B ligand share relative to baseline. Conversely, ITO66T began with a 10.2-fold baseline HLA-B intensity deficit relative to HLA-A; even a 5.4-fold HLA-B proteomic rise translated to a 0.24× linear-scale intensity-gain ratio, leaving de novo HLA-B ligand expansion muted (1.11×; Figure 5C; Supplementary Table S9). Strong de novo HLA-B expansion also appeared in ovarian UWB1.289 (2.76× [43]), while newly synthesized HLA-B protein rose 2.43-fold relative to HLA-A at 24 h in pulsed-SILAC Ma-Mel-63a [18]. Across strongly HLA-B-induced lines, HLA-B siblings consistently outgained same-protein HLA-A siblings across four platforms: by +0.984 log_2_ in ITO58M, +1.242 log_2_ in UWB1.289, and +1.102 log_2_ in Newey CRC01 [17] (CRC05 and 24 h Ma-Mel-63a in Supplementary Table S9; Figure S3B).

**Figure 5.**
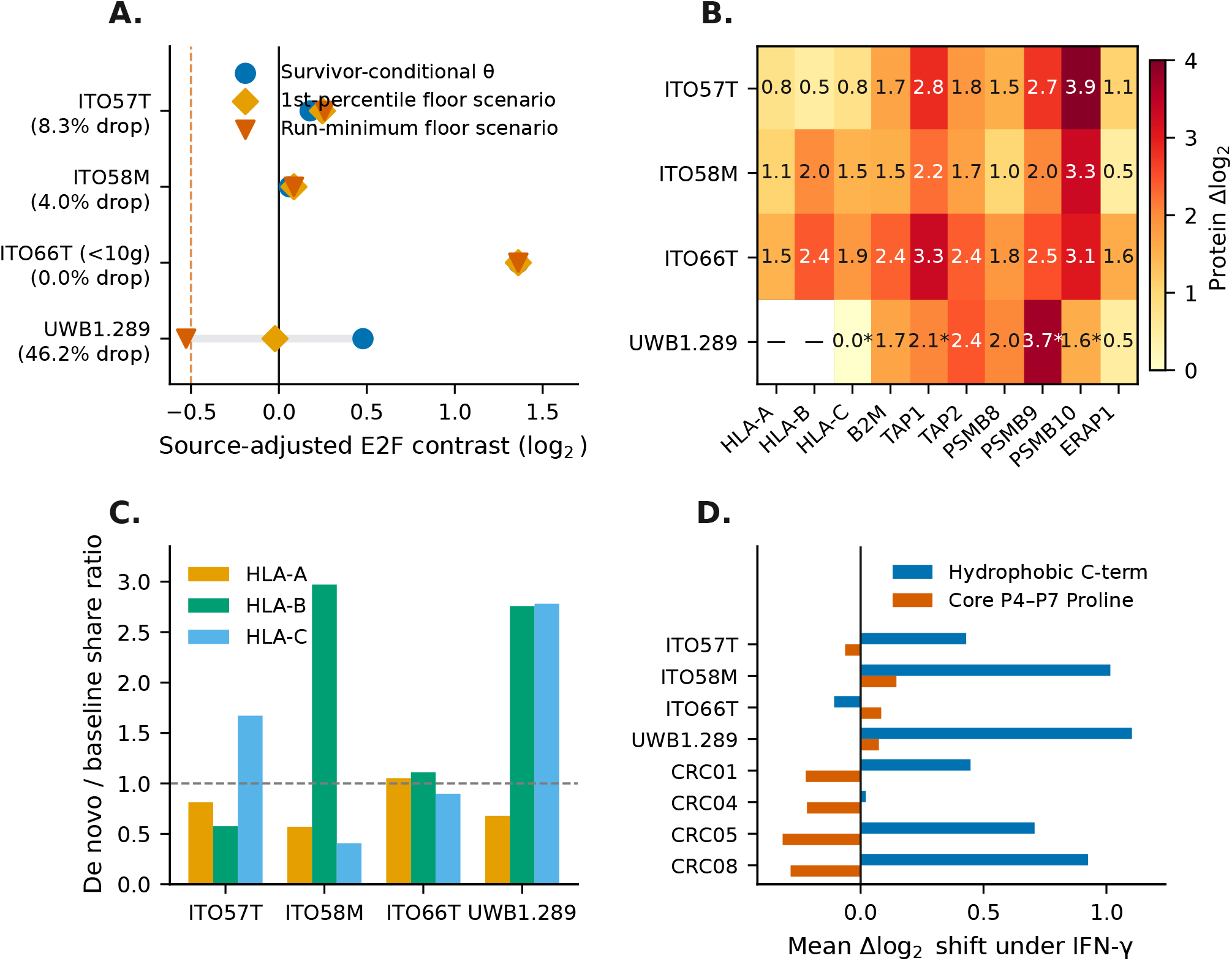
Heavy-chain HLA-B locus reallocation, immunoproteasome C-terminal motif shifts, and detection-floor sensitivity under IFN-*γ*. **A.** Detection-floor sensitivity of source-adjusted *Hallmark E2F Targets* contrasts (*θ*, log_2_) across ITO57T, ITO58M, ITO66T (five supported source genes, +1.361), and UWB1.289 (46.2% [36*/*78] of pairs lost replicate support; 44.9% [35*/*78] had zero treated detections in at least one member) under survivor-only estimation (blue circles) versus 1st-percentile (gold diamonds) and run-minimum (vermilion triangles) detection-floor substitutions (5th-percentile +0.061 in Table S9). **B.** Whole-cell proteome Δ log_2_ fold changes (IFN-*γ* vs. control) across core APPM components, immunoproteasome subunits (*PSMB8/9/10* ), and classical HLA heavy chains (asterisk marks 1–2*/*4 control detections in UWB1.289). **C.** Ratio of de novo post-IFN-*γ* repertoire share to baseline share across HLA-A, HLA-B, and HLA-C allotypes (2.76× HLA-B gain in UWB1.289; 0.14× linear-scale intensity-gain ratio in ITO57T; muted 1.11× HLA-B share and *−*0.048 log_2_ divergence in ITO66T). **D.** Mean surviving peptide Δ log_2_ presentation shift between hydrophobic (F, W, Y, L, I, V, M, A) and non-hydrophobic C-termini (blue; positive in 88% [7*/*8], Mann–Whitney BH *q <* 4.0 × 10^−3^ in 75% [6*/*8]) and between P4–P7 proline-containing and non-proline ligands (vermilion; *q* ≤ 1.6 × 10^−8^ across all 4 Newey PDOs) across eight IFN-*γ* backgrounds.

Concurrently, immunoproteasome induction reshaped C-terminal cleavage and central-bulge composition across eight IFN-*γ* backgrounds (three Bathini PDOs, Chong UWB1.289, and four Newey PDOs; Mann–Whitney tests, Figure 5D): among surviving peptides, hydrophobic C-termini shifted positively relative to non-hydrophobic C-termini in 88% (7 of 8) of IFN-*γ* contrasts, reaching FDR significance in 75% (6 of 8), while P4–P7 proline-containing ligands rose relative to non-proline ligands across all four Newey PDOs (*q* ≤ 1.6 × 10^−8^; Figure 5D). Under deep inflammatory remodeling in UWB1.289, this coordinated heavy-chain and proteolytic turnover drove 46.2% of 1:1 allele-matched *Hallmark E2F Targets* versus control peptide pairs below replicate detection limits. Consequently, the survivor-only E2F contrast flipped sign under run-minimum detection-floor substitution (from +0.478 to −0.527 log_2_; Figure 5A; Supplementary Table S9), underscoring why collective normalized 9-mer distributions provide a more stable readout than individual survivor-only pathway scores.

### Isogenic processing-machinery knockouts isolate opposing ER length rulers and TAP-independent signal-peptide routing

Both our external IFN-*γ* validation in HAP1 knockouts (where untreated *TAP1/2*-deficient cells started in a signal-peptide-enriched basal state) and our primary lung-tumor ERAP1 correlation pointed directly to endoplasmic reticulum (ER) gatekeepers. To isolate how each ER processing component shapes peptide length and protein-origin biases causally, we analyzed 15,140 baseline HLA-I peptides across 11 isogenic CRISPR knockouts in human HAP1 cells [25], first comparing length retention across all 11 knockouts and then isolating TAP-independent signal-peptide routing in same-batch *TAP1* and *TAP2* knockouts (Figure 6). Deleting ERAP1 reduced retention of wild-type baseline 8-mers (29.1%) relative to 10-mers (48.7%), with 78.1% of newly appearing ligands spanning 10–11 residues (Figure 6A–B). Conversely, knocking out peptide-loading-complex and glycan editors (*TAPBP*, *PDIA3*, *GANAB*) depleted long ligands (10–11-mer versus 8–9-mer odds ratio relative to wild type of 1.41 in *ERAP1* knockout versus 0.45 in *TAPBP* knockout; Figure S4C).

**Figure 6.**
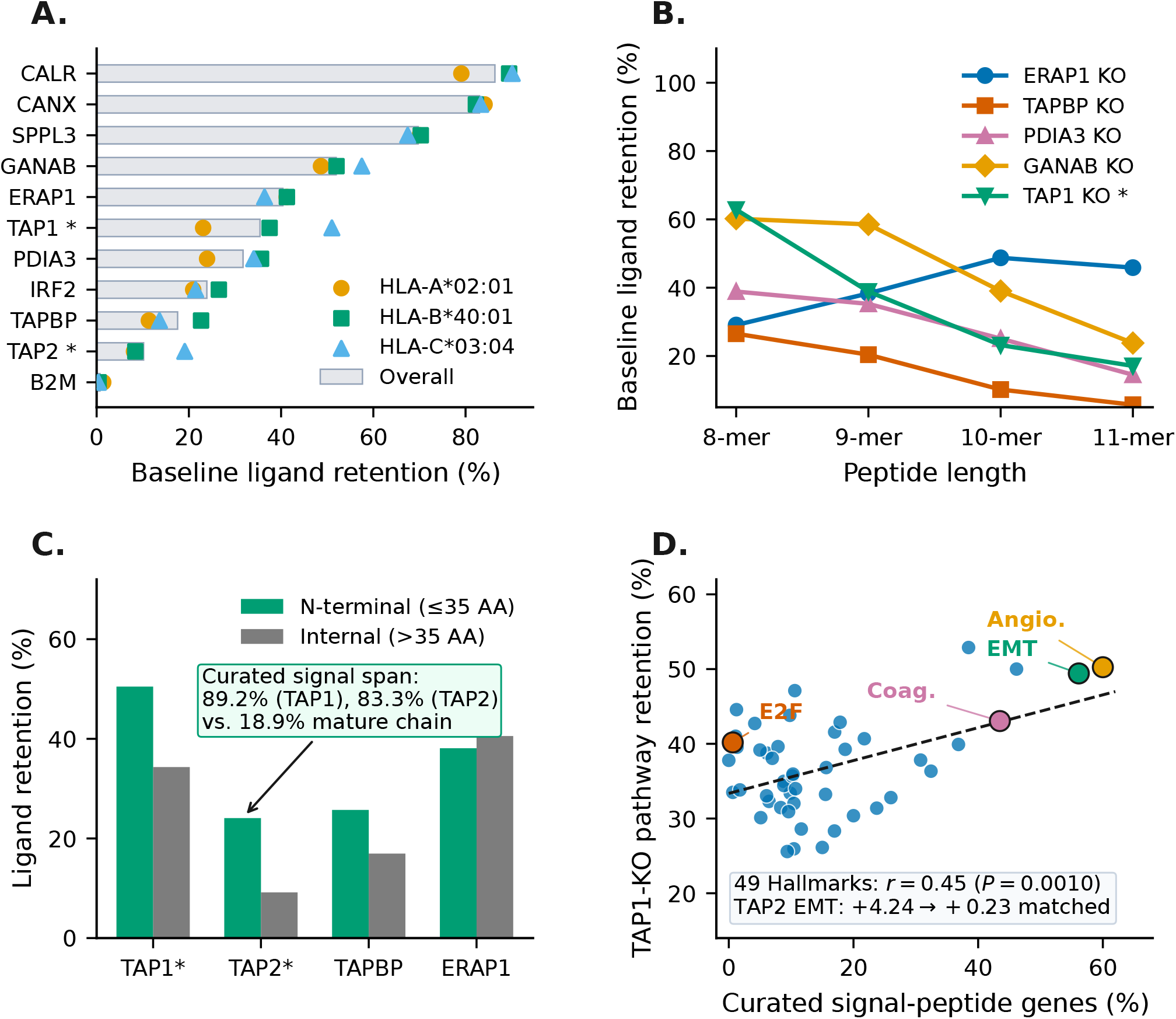
Opposing ER length rulers and TAP-independent signal-peptide retention across 11 HAP1 CRISPR APPM knockouts. **A.** Overall (*N* = 15,140 WT baseline ligands, gray bars) and allotype-stratified retention (≥ 2 of 3 replicates) across all 11 HAP1 knockouts [25] (asterisk denotes exact 2020-11-27 WT HLA-I acquisition batch). **B.** Opposing 8–11-mer length retention profiles in *ERAP1* knockout versus peptide-loading-complex/glycan knockouts (*TAPBP*, *PDIA3*, *GANAB*) and *TAP1* knockout. **C.** Preferential retention of N-terminal 1–35 AA peptides relative to internal *>* 35 AA peptides in same-batch *TAP1* and *TAP2* knockouts versus *TAPBP* and *ERAP1* knockouts, annotating exact curated UniProt signal-peptide span retention (89.2% [91*/*102] in *TAP1* -KO and 83.3% [85*/*102] in *TAP2* -KO vs. 18.9% [141*/*747] for mature-chain peptides downstream on the same proteins). **D.** Exploratory correlation between curated UniProt signal-peptide gene fraction and mean pathway ligand retention across 49 MSigDB Hallmark sets (≥ 10 genes) in *TAP1* knockout (*r* = 0.454*, P* = 1.04 × 10^−3^; *r* = 0.688*, P* = 4.69 × 10^−8^ in *TAP2* knockout), with topology-matched *Hallmark EMT* attenuation annotated.

Loss of the TAP1/TAP2 transporter in the same acquisition batch exposed an equally sharp topological bias in pathway retention. Peptides within N-terminal positions 1–35 showed a 43.6-fold survivor intensity advantage relative to internal peptides (*>* 35 AA) in *TAP2* knockout (24.1% vs. 9.2% retention; Figure 6C). We cross-classified all 15,130 coordinate-mapped ligands (excluding 10 unmapped sequences) by N-terminal position and UniProt signal-peptide annotation. TAP-independent sparing concentrated in signal-annotated N-terminal peptides (1–35 residues, *n* = 140), reaching 77.1% retention (+6.22 survivor median Δ log_2_ relative to WT) in *TAP2* knockout and 87.1% in *TAP1* knockout. Unannotated N-terminal peptides (*n* = 894) fell to 15.8% retention and −1.74 Δ log_2_ relative to WT in *TAP2* knockout (Supplementary Table S4). We then mapped exact peptide intervals against curated UniProt signal-peptide cleavage spans (8 ligands straddling cleavage junctions excluded from strict span comparisons; Figure S4A–B). Peptides strictly inside cleaved signal spans (*n* = 102) retained 89.2% (91 of 102; survivor median +4.87 Δ log_2_ vs. WT) in *TAP1* knockout and 83.3% (85 of 102; +6.56 Δ log_2_) in *TAP2* knockout. By contrast, mature-chain peptides downstream of the cleavage site on the exact same proteins retained only 41.2% (308 of 747) and 18.9% (141 of 747; Figure 6C), consistent with co-translational ER entry [20, 21]. Across 49 MSigDB Hallmark sets with ≥ 10 quantified genes, pathway retention tracked signal-peptide gene fraction (*r* = +0.688 in *TAP2* knockout; +0.454 in *TAP1* knockout; Figure 6D). Comparing *Hallmark Epithelial–Mesenchymal Transition (EMT)* peptides against topology-matched secretory/ER/membrane non-EMT peptides—rather than all non-EMT peptides—cut apparent EMT sparing from +1.30 to +0.34 log_2_ in *TAP1* knockout and from +4.24 to +0.23 log_2_ in *TAP2* knockout (Figure 6D; Supplementary Table S4B). These knockouts confirm that ERAP1 and peptide-loading-complex editors act as opposing peptide-length rulers, whereas cleaved N-terminal signal sequences bypass TAP loss and drive apparent pathway enrichment unless protein topology is matched.

### Baseline surface occupancy and predicted MHC affinity predict post-IFN-*γ* antigen persistence

IFN-*γ* triggers extensive immunoproteasomal turnover and HLA-B reallocation, causing 31.8% of baseline ligands in ovarian carcinoma (739 of 2,327 observations, and 46.2% of matched E2F pairs) to lose replicate support during immune attack. To test the practical consequence for cancer vaccine and TCR-therapy target selection, we asked whether baseline (*t* = 0) measurements alone predict which individual HLA-I antigens persist after cytokine challenge across *N* = 6,998 baseline ligand observations (6,048 sequences) in Bathini organoids [13] and Chong ovarian cells [43]. Models used nine *t* = 0 features (baseline HLA-I MS intensity, full baseline replicate detection, parent-protein abundance, predicted MHC affinity, HLA-B locus assignment, hydrophobic and acidic C-termini, central P4–P7 proline, and 9-mer length) evaluated by leave-one-background-out (LOBO) and gene-disjoint LOBO out-of-background AUROC (Figure 7; Supplementary Tables S10 and S16). We benchmarked three post-IFN-*γ* binary endpoints: continued detection (retention), above-median post-IFN-*γ* abundance (high-occupancy persistence), and retained ligands maintaining a log_2_ fold change within 1 unit of the within-background survivor median (at least median minus 1; durability). Baseline intracellular parent-protein abundance carried poor predictive value across every endpoint (AUROC = 0.455 retention, 0.512 high-occupancy persistence, 0.418 durability; Figure 7A,D). Because baseline intensity scales and retention rates differ across cohorts, unstratified pooled logistic regression inverted the apparent affinity weight (retention AUROC = 0.635, durability AUROC = 0.480). By contrast, within-cohort *z*-standardized ridge regression trained on post-treatment outcomes imputed at the 1st-percentile detection floor restored positive predicted MHC affinity and HLA-B locus contributions and raised retention AUROC to 0.725 (vs. 0.703 for baseline HLA-I MS intensity alone; STAR Methods; Figure 7A,C–D).

**Figure 7.**
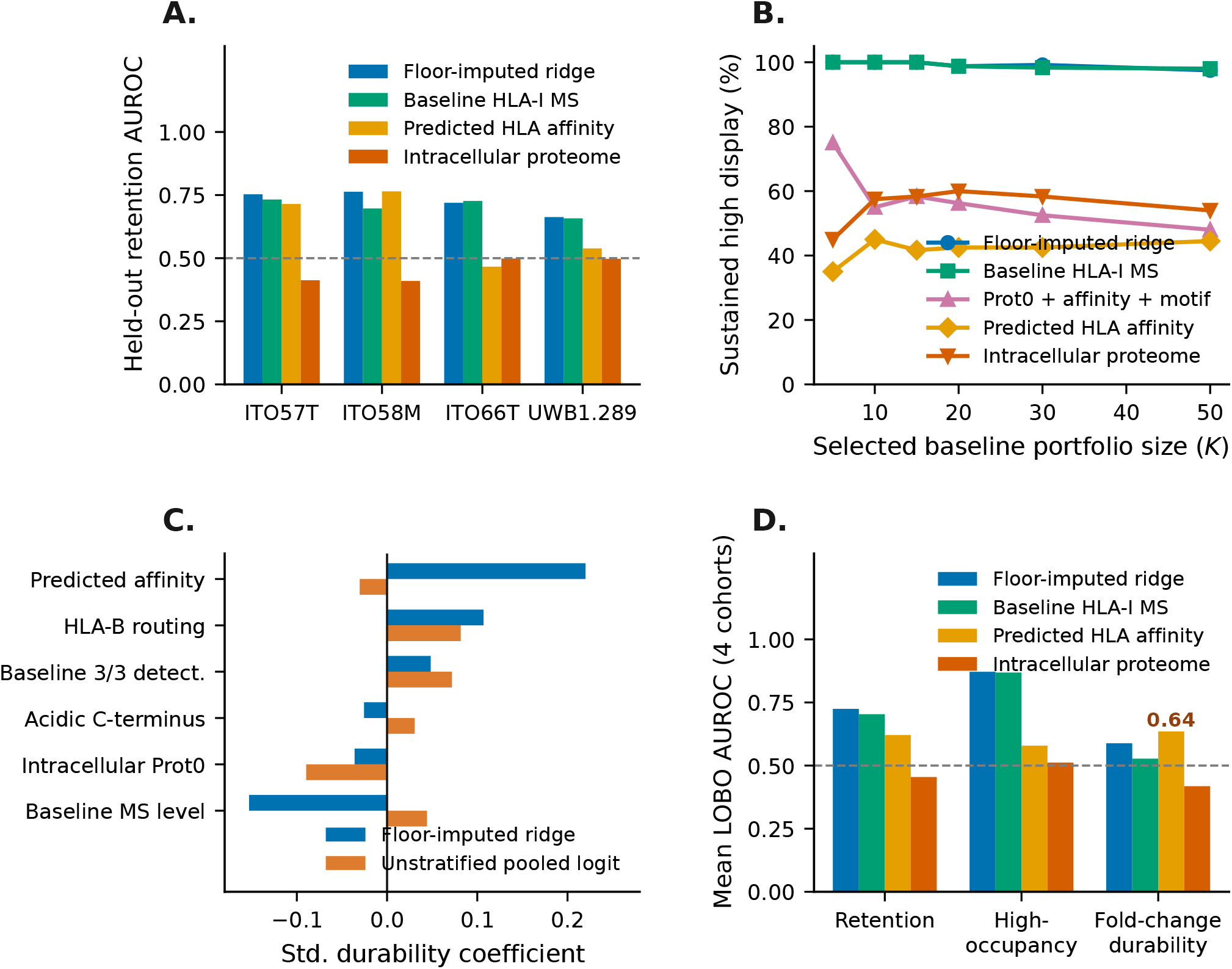
Leave-one-background-out prediction of post-IFN-*γ* antigen persistence across *N* = 6,998 baseline ligand observations. **A.** Out-of-background detection-retention AUROC across colorectal PDOs and cross-tissue ovarian carcinoma UWB1.289 comparing floor-imputed ridge (0.725), baseline HLA-I MS intensity (0.703), predicted MHC affinity (0.621), and intracellular proteome (0.455). **B.** Sustained post-IFN-*γ* above-median display rate (%) versus selected baseline portfolio size *K* (98.8% Top-20 rate for both floor-imputed ridge and baseline HLA-I MS intensity). **C.** Standardized model coefficients for fold-change durability comparing within-cohort standardized floor-imputed ridge (blue) against unstratified pooled logistic regression (vermilion). **D.** Mean four-cohort LOBO AUROC across all three endpoints, showing near-equal high-occupancy persistence for floor-imputed ridge (0.872) and baseline HLA-I MS intensity (0.869), while predicted MHC affinity leads overall fold-change durability (0.635 vs. 0.588 floor-imputed ridge and 0.527 baseline HLA-I MS).

Comparing floor-imputed ridge against single predictors revealed a clear division of labor across endpoints and abundance tiers (Figure 7B,D; Supplementary Tables S5, S10, and S13). Across the full dynamic range, baseline HLA-I MS intensity alone nearly matched the nine-feature ridge model for high-occupancy persistence (AUROC = 0.869 vs. 0.872; identical 98.8% Top-20 persistence; Figure 7B,D). For relative fold-change durability overall, MHCflurry predicted binding affinity [4] led all comparators (AUROC = 0.635 vs. 0.588 for floor-imputed ridge and 0.527 for baseline intensity; Figure 7D). Within the middle baseline-intensity tercile, floor-imputed ridge lifted retention from 0.613 to 0.679 and durability from 0.536 to 0.623 relative to baseline intensity (while predicted MHC affinity reached 0.638; Figure S4D; Supplementary Table S5). In the cross-tissue ovarian UWB1.289 fold (1,294 ligands from genes absent from the colorectal training folds), high-occupancy persistence remained 0.863 for floor-imputed ridge and 0.860 for baseline intensity (complete 12-row gene-disjoint benchmark in Supplementary Table S13). Practically, baseline HLA-I intensity identifies the most abundant surviving targets overall, whereas predicted MHC affinity and HLA-B locus context predict relative durability under inflammatory remodeling.

## Discussion

Integrating 11 multimodal human cohorts resolves a central paradox in immunopeptidomics by reframing HLA-I presentation as an inverse distributional sensing problem. Whereas forward presentation models predict individual peptide binding from genotype and expression [2–5], our inverse analysis shows why passive protein-stock projections fail while paired repertoire shifts succeed. Individual peptide abundances decouple from mature parent-protein levels because presentation draws continuously on ubiquitylated substrates, nascent turnover, and intracellular sorting [8, 11–13], while baseline-free tumor biopsies mix donor HLA polymorphism with vascular and myeloid stroma [41]. Subtracting each donor’s paired baseline removes static baseline polymorphism and exposes a distributed processing-channel readout: paired 9-mer compositional shifts transfer inflammatory and signaling perturbation states across non-overlapping source genes, distinct tissues, independent studies, and disjoint four-digit HLA alleles.

Our empirical Kitagawa–Oaxaca decomposition and independent external validations establish the two complementary mechanisms behind this cross-genotype transfer. Conditional HLA-A/B/C locus reallocation alone achieves high cross-study discrimination (AUROC = 0.924). Yet projecting our allele-agnostic 9-mer decoder onto the same decomposition reveals that 76.8% of strict cross-study linear separation arises from within-locus motif remodeling rather than locus-share shifts or peptide-assignment coverage alone. These two levers exhibit complementary geometric symmetries across human genotypes: within-locus proteolytic and trimming shifts align along shared sequence coordinates across unrelated donors, whereas between-locus HLA-B expansion rotates with each donor’s polymorphic HLA-B anchor motif. Consequently, a strictly linear genotype-blind sensor primarily reads within-locus remodeling and generalizes even when locus shares remain flat (such as SK-Mel-28 drug resistance or high-basal-HLA-B HAP1 cells), while pairing unsupervised peptide-motif deconvolution with within-locus motif shifts provides a natural hybrid design whenever both heavy-chain switches and locus-invariant signaling responses must be decoded without HLA typing. Independent evaluation on two external cohorts confirms both levers experimentally. Type-I IFN-*α* in human pancreatic *β*-cells [34] triggers the same HLA-B expansion and within-locus motif shift as IFN-*γ*. Meanwhile, isogenic HAP1 processing knockouts under IFN-*γ* [44] show that within-locus 9-mer motif remodeling persists and even amplifies without ERAP1 trimming, whereas TAP1/TAP2 loss traps untreated cells in a signal-peptide-enriched basal state that IFN-*γ* largely reverses. Together with our six-omic lung tumor and 11-knockout HAP1 maps, these findings connect transferable repertoire shifts to ISRE-driven HLA-B heavy-chain gain [17, 30–33], immunoproteasome C-terminal cleavage [26, 29], cytosolic ubiquitylation, and opposing ERAP1 versus peptide-loading-complex length rulers [22, 23, 25].

These mechanistic bounds directly inform quantitative immunopeptidomics and target prioritization. In heterogeneous biopsies, stromal and myeloid HLA-I expression covaries with vascular and inflammatory programs [37, 41], favoring paired longitudinal sampling or cellular deconvolution over single-snapshot decoding. Under rapid inflammatory turnover, missing-not-at-random dropout below the detection floor can flip survivor-only pathway contrasts [39, 40], and under TAP deficiency, cleaved N-terminal signal sequences bypass transport (83.3%–89.2% retention) and create apparent pathway enrichment unless secretory/ER/membrane topology is matched [20, 21, 25]. Across mass-spectrometry workflows, combining TMT MAPKi-treated runs with pulsed-SILAC mock controls attenuates genotype-blind 9-mer motif decoding while preserving transfer of a curated eight-gene melanoma differentiation-antigen panel [16, 18]. For post-IFN-*γ* antigen prioritization, our benchmarks show a practical division of labor: whole-cell intracellular proteomics fails to anticipate surface persistence, baseline HLA-I MS intensity captures high-occupancy survival across the broad dynamic range, and predicted MHC binding affinity alongside HLA-B locus context predict relative fold-change durability and sharpen candidate ranking among peptides of comparable starting abundance. Together, framing HLA-I presentation as an inverse processing-channel sensor explains both why bulk single-biopsy transcriptome decoding stalls and how paired compositional shifts can monitor intracellular pathway responses across genetically diverse patients.

### Limitations of the study

Several constraints bound these conclusions. Tryptic K-*ε*-GG ubiquitylation site counts in primary lung tumors pool degradative and signaling remnants rather than measuring turnover flux directly, and dynamic MEK-inhibitor ubiquitylome profiling was limited to SKMEL5 melanoma cells. The pulsed-SILAC resistance challenge evaluates eight runs from a single parental/resistant SK-Mel-28 pair, where repeated time points provide within-lineage evidence rather than multi-patient replication, and cross-study transfer across the five discovery cohorts operates where intervention class partially covaries with study. Heavy-chain intensity-gain ratios are measured on the MS instrument scale without cross-protein molar calibration standards, and the primary human islet dataset in the IFN-*α* study lacked paired untreated donor controls. Finally, bulk lysate-IP and mild-acid-elution immunopeptidomics measure HLA-I-associated peptide repertoires rather than single-cell heterogeneity or T-cell receptor recognition, which remain key next-step experimental bridges.

## Resource availability

### Lead contact

Further information and requests for resources and analytical code should be directed to and will be fulfilled by the lead contact, Amir Asiaee.

### Materials availability

This study did not generate new wet-laboratory reagents or cell lines.

### Data and code availability

- **Data:** This paper analyzes existing, publicly available data. All 11 multimodal human cohorts are available from the ProteomeXchange Consortium / PRIDE partner repository (PXD017407 [15], PXD014017 [42], PXD031634 [17], PXD043770 [41], PXD065279 [13], PXD006939 [43], PXD056426 [25], PXD029860 [16], PXD054097 [18], PXD045265 / PXD045211 [34], and PXD085470 / PXD085506 [44]), MassIVE (MSV000090437 [45]), and NCBI Gene Expression Omnibus (GSE144373 [15], GSE185284 [16], and GSE238195 / GSE250586 [41]).
- **Code:** Deterministic analysis, Kitagawa–Oaxaca decomposition, manifest validation, figure-generation, R Markdown walkthrough reports, and numerical-consistency programs (fixed random seed 20261116, together with the complete 35-contrast roster and fold predictions) are publicly available at https://github.com/ AsiaeeLab/hlai-shift-sensing.
- Any additional information required to reanalyze the data reported in this paper is available from the lead contact upon request.

## Acknowledgments

This work grew out of collaborative discussions among A.A., S.A.M., and N.J. exploring distributional representations of cellular immunity. We thank the investigators and patients who contributed to all 11 public multi-omic cohorts. Large language models (Claude, Gemini, and GPT) assisted with analytical code review, LaTeX formatting, and prose editing under author supervision; all statistical modeling, primary dataset verification, and scientific conclusions are the authors’ own.

## Author contributions

Conceptualization, A.A., S.A.M., and N.J.; methodology and mathematical formulation, A.A. and N.J.; formal analysis, software, and data curation, A.A. and N.J.; immunological and clinical interpretation, S.A.M., N.J., and A.A.; writing – original draft and visualization, A.A.; writing – review & editing, A.A., S.A.M., and N.J.

## STAR Methods

### Key resources table

| **Reagent or resource** | **Source** | **Identifier** |
|---|---|---|
| **Deposited data** |  |  |
| Stopfer CDK4/6i melanoma TMT & RNA-seq | Stopfer et al. [15] | PRIDE: PXD017407; GEO: GSE144373 |
| Newey colorectal PDO HLA-I & proteome | Newey et al. [17, 42] | PRIDE: PXD014017, PXD031634 |
| Velz primary medulloblastoma (*N* = 28) | Velz et al. [41] | PRIDE: PXD043770; GEO: GSE238195, GSE250586 |
| Bathini MHC1-TIP PDOs & A375 | Bathini et al. [13] | PRIDE: PXD065279 |
| Chong ovarian UWB1.289 IFN-*γ* | Chong et al. [43] | PRIDE: PXD006939 |
| Shapiro HAP1 11-gene CRISPR APPM atlas | Shapiro et al. [25] | PRIDE: PXD056426 |
| Abelin MONTE six-omic LUAD (*N* = 10) | Abelin et al. [45] | MassIVE: MSV000090437 |
| Stopfer MEKi melanoma TMT, xenograft & Ub | Stopfer et al. [16] | PRIDE: PXD029860; GEO: GSE185284 |
| Bernhardt pulsed-SILAC MAPKi resistance | Bernhardt et al. [18] | PRIDE: PXD054097 |
| Carré IFN-*α* *β*-cell & islet HLA-I | Carré et al. [34] | PRIDE: PXD045265, PXD045211 |
| Aranha HAP1 APPM-KO ± IFN-*γ* | Aranha et al. [44] | PRIDE: PXD085470, PXD085506 |
| Reviewed human proteome & topology (20,188 genes) | UniProtKB/Swiss-Prot | Curated signal-peptide (FT_SIGNAL) and transmembrane spans |
| MSigDB Hallmark gene sets (50 pathways) | Liberzon et al. [47] | v2023.2.Hs |
| **Software and algorithms** |  |  |
| MHCflurry pan-allele MHC-I predictor | O’Donnell et al. [4] | v2.3.13, models 2.2.0/2.3.0 (https://github.com/openvax/mhcflurry) |
| Python and statistical modeling suite | Python Software Foundation | Python 3.10.12; scikit-learn 1.7.2 (RidgeCV, LogisticRegression) |
| Deterministic multi-cohort analysis suite | This paper | https://github.com/AsiaeeLab/hlai-shift-sensing (seed 20261116) |

### Experimental model and study participant details

All analyses used de-identified, publicly deposited human tumor biopsy, patient-derived organoid, and cell-line datasets collected under institutional ethical approvals reported in the originating publications (Table 1), including *N* = 28 primary medulloblastoma resections [41] and *N* = 10 treatment-naive CPTAC primary lung adenocarcinoma tumors [45]. Technical LC–MS/MS injections were aggregated strictly within biological replicates before modeling so biological replicates, cell lineages, or patients served as the unit of inference. Assay compartments were distinguished throughout: Bathini et al. [13] used mild-acid surface HLA-I elution, whereas the remaining immunopeptidomics cohorts purified HLA-I complexes by immunoprecipitation from whole-cell or tumor lysates. Provenance review enforced five design safeguards: (i) in the Stopfer melanoma panels [15, 16] (319,406 curated peptide observations across 143 TMT labels in the MEKi panel [16], with Stopfer SKMEL28 and Bernhardt SK-Mel-28 treated as the same lineage and purged from training whenever held out), DMSO controls occupied lower TMT channels and kinase inhibitors occupied upper channels within each plex, while matched RNA-seq, proteome (5,182 genes), and K-*ε*-GG ubiquitylome (702 genes) were acquired exclusively in SKMEL5, and the CDK4/6i cohort served as a channel-ordering provenance check outside the 35-contrast IFN-*γ*/MAPKi benchmark; (ii) in the Newey colorectal organoid panel [42], single-sample versus paired comparisons used strictly same-era 2018 biological replicates (*n* = 34 across four PDOs) to avoid the 2017 untreated versus 2018 treated batch split; (iii) in the Shapiro HAP1 knockout atlas [25], transporter analyses focused on *TAP1* and *TAP2* knockouts sharing the exact 2020-11-27 HLA-I acquisition batch with wild-type replicates 1–3; (iv) in the Bernhardt pulsed-SILAC panel [18] (85,411 observations across 28 pulse-labeled entries, with Ma-Mel-63a DMSO runs shared between published Tables 7 and 9 and late mock runs acquired at 72 h), full-text methods verification corrected swapped Medium/Heavy label polarity in published Ma-Mel-63a Table 4, verified that UKE-Mel-105b deposited Table 8 assigns 400 unique 9-mers to *HLA-B*35:01* (whereas *HLA-B*25:01* has zero IPD-IMGT/HLA records), and reconciled shared 9-mer denominators (869*/*3,167 in contrast-eligible resistance Tables 7–11 vs. 961*/*3,490 across all curated tables); and (v) in the two independent external cohorts, Carré et al. [34] primary islets lacked paired basal donor runs and were analyzed separately from the paired-shift benchmark, while Aranha et al. [44] matched DIA proteomics confirmed intact intracellular IFN-*γ* signaling across all four HAP1 genotypes.

## Method details

### Simplex sequence representations, six-family benchmark, and exact Kitagawa–Oaxaca decomposition

Unified symbol definitions, the 11-cohort characteristic matrix, and per-task machine learning specifications (observation unit, *X*, *Y* , validation split, and evaluation metric) are consolidated in Supplementary Tables S15 and S16. For biological sample *s* with nonnegative MS intensities 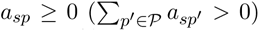 across canonical 9-mer peptides *p* ∈ P (using published peptide identifications per deposit, 10% category-specific Peptide-PRISM FDR in Bernhardt et al. [18], and unit presence weights *a_sp_* ≡ 1 in Velz et al. [41]), normalized composition is 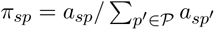, satisfying 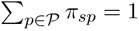. Any linear sequence map Φ ∈ R*^d^*^×|P|^ yields repertoire summary *q_s_* = Φ*π_s_* and paired compositional shift Δ*q_c_* = Φ(*π_c,_*_1_ − *π_c,_*_0_), which under an additive donor-baseline model *q_d,t_*= *b_d_* + *F_d_*(*z_t_*) cancels uniform global abundance scaling and static baseline donor terms *b_d_* while retaining donor-dependent responses *F_d_*(*z*_1_) − *F_d_*(*z*_0_) to intracellular states *z*_0_*, z*_1_, empirically tested across held-out lineages and studies. Canonical MS-isobaric *I* = *L* harmonization was evaluated alongside database 20-AA coding across all 35 contrasts (resolving I/L reporting in Bernhardt Ma-Mel-63a Table 4 vs. I-to-L in Tables 7–11). For anchor-blind P4–P7 chemistry, the residue-to-class map *κ* : A → C partitions the 20 standard amino acids into four physicochemical classes C = {*H, P,* −, +} with *H* = {A, I, L, M, V, F, W, Y, P}, *P* = {C, N, Q, S, T, G}, − = {D, E}, and + = {R, H, K}. Over the 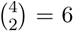 unordered position pairs (*i, j*) within P4–P7 and 4^2^ = 16 ordered class pairs (*c, d*) ∈ C^2^, the 96-feature vector 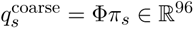 has coordinates

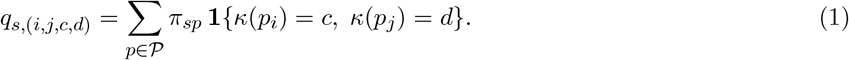

**Proposition 1** (Exact affine dimension of the P4–P7 pairwise chemistry map). Over the 4^4^ = 256 *four-class assignments on positions* {4, 5, 6, 7}*, the linear map* Φ : R^256^ → R^96^ *has* rank(Φ) = 67*, and its restriction to the probability simplex* Δ^255^ *spans an affine subspace of exact dimension* 66.

*Proof.* Real orthogonal contrast tensor products on {1, 2, 3, 4}^4^ decompose R^256^ into orthogonal ANOVA interaction orders 0, 1, 2, 3, 4 of dimensions 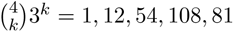. The six pairwise marginals annihilate interaction orders 3 and 4 while spanning orders 0, 1, 2, yielding rank(Φ) = 1+12+54 = 67 and affine simplex dimension 67−1 = 66.

To partition any paired repertoire shift Δ*q* into between-locus reallocation and within-locus motif remodeling, let *w_ℓt_* denote the fraction of total observed 9-mer mass assigned to locus group *ℓ* (HLA-A, HLA-B, HLA-C, or Unassigned) at condition *t* ∈ {0, 1} (via standardized donor-specific MHCflurry ≤ 500 nM hard assignment and soft inverse-IC_50_ sensitivity weighting), and let *µ_ℓt_* denote the conditional mean feature vector within group *ℓ*. Because *q_t_* = Σ_ℓ_ *w_ℓt_µ_ℓt_*, any group observed at both conditions satisfies the exact symmetric Kitagawa–Oaxaca identity

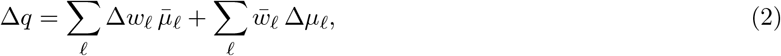

where Δ*w_ℓ_* = *w_ℓ_*_1_ − *w_ℓ_*_0_, *w̄_ℓ_* = (*w_ℓ_*_1_ + *w_ℓ_*_0_)*/*2, Δ*µ_ℓ_* = *µ_ℓ_*_1_ − *µ_ℓ_*_0_, and *µ̄_ℓ_* = (*µ_ℓ_*_1_ + *µ_ℓ_*_0_)*/*2 (max algebraic residual *<* 10^−16^). Projecting both terms onto the identical frozen outer-fold linear decoder weights *β̂* decomposes held-out linear separation without refitting; external classification scores add the frozen 35-contrast logistic intercept *b* = −1.049 (Table S11B).

Across single-biopsy and paired-shift benchmarks, we evaluated six representation families (pairing canonical prose names with internal table identifiers): R0 (log total MS intensity, detected ligand count, length fractions in Newey, and all-position K/R/L shares in pulsed-SILAC); R1 (Bulge-4c [Coarse96], equal-weight Count96, and *M* = 500 depth-subsampled controls); R2 (Pooled-AA [AA20], Bulge-AA [P4–P7 Pos80], Flank [P1, P3, P8], Anchors (P2, P9) [Anchor40], and Full (P1–P9) [PosAA180] in both database and *I* = *L* coding); R3 (RBF kernel on Full (P1–P9)); R4 (Seq-ID, exact canonical 9-mer identity *π_s_*); and R5 (Gene-Share, first-accession source-gene presentation shares, and R5b, the fixed eight-gene melanoma differentiation antigen share: *PMEL, DCT, TYRP1, MLANA, TYR, SOX10, RAB38, MITF* ).

### Proteome–peptidome elasticity, replicate disattenuation, and stromal collinearity

Paired perturbation survival required detection in *n*_0_ ≥ ⌈2*n*_ctrl_*/*3⌉ control and *n*_1_ ≥ ⌈2*n*_trt_*/*3⌉ treated biological replicates (*n* = 4 HLA-I and *n* = 4 proteome replicates per group in UWB1.289; ≥ 2 detections per arm in Newey motif contrasts). From within-condition replicate variances 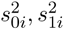 and squared fold-change standard error 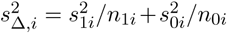, median-SE replicate reliability sensitivity was computed as 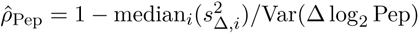 (and analogously *ρ̂*_Prot_, clipped to [0.1, 1]), giving linear-regression disattenuation sensitivity 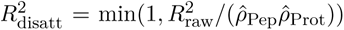. Multiplicity-matched sibling-split nulls simulated 500 independent Gaussian draws 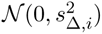 per peptide under identical true fold changes within each multi-ligand gene *g*. In the *N* = 28 Velz medulloblastomas [41], cross-validated peptide scores for bulk *Hallmark Angiogenesis* mRNA were tested for partial correlation after conditioning on methylation subgroup, *HLA-A/B/C/B2M*, endothelial (*CDH5, VWF, KDR, FLT1, CLDN5, TIE1, ENG*), and myeloid (*CD68, CD163, C1QA, C1QB, AIF1, CSF1R*) log_2_(1 + TPM) expression.

### MONTE six-omic regressions, two-way demeaning, and within-allele ERAP1 analysis

Reviewed human Swiss-Prot (20,188 genes) supplied curated signal-peptide cleavage spans and transmembrane annotations. Across *N* = 7,594 quantified proteins in the Abelin MONTE LUAD cohort [45], gene-level log_2_(1 + *N*_HLA-I_), log_2_(1 + *N*_HLA-II_), and their difference were regressed via HC3-robust OLS on log_2_(MW), log_2_(1 + *N*_Lys_) (baseline specification without lysine count in Figure 4A and Table S8A), spectral abundance, identified PTM site counts, and Secretory/ER/Membrane status. Within-gene across-patient panels were evaluated both under pre-intersection sample-median/gene centering with gene-clustered SEs (*N* = 10,056 pairs across 1,816 genes in noIP; *N* = 10,003 across 1,844 genes in FT) and via post-intersection Gauss–Seidel alternating projections removing gene and patient fixed effects on the complete intersection (*N* = 9,910 pairs across 1,786 genes) with Cameron–Gelbach–Miller two-way clustered SEs (*t*_9_ small-cluster reference *P* = 0.0085) and a repeated-proteome 2SLS sensitivity fit using FT proteome to instrument noIP proteome. Within-allele ERAP1 analysis demeaned peptide length and tumor ERAP1 TMT abundance within each of 16 exact 4-digit HLA-I alleles shared across ≥ 2 patients (*N* = 35 allele–patient pairs), evaluated by patient-clustered *t*-tests and exact 10! = 3,628,800 whole-patient ERAP1 permutations (*P* = 0.00233).

### Detection-floor scenarios, heavy-chain intensity-gain ratios, HAP1 signal-span audit, and persistence

For source-adjusted pathway contrasts (*θ*, the source-gene-weighted mean target-minus-control Δ log_2_ shift after subtracting matched parent-protein Δ log_2_), baseline target ligands (*Hallmark E2F Targets*) were matched 1:1 without replacement to equal-length non-program control ligands within the exact same predicted 4-digit HLA allele (MHCflurry ≤ 500 nM [4]) under baseline peptide, parent-protein, and log-affinity calipers. Pairs with zero treated detections in a member were evaluated under detection-floor sensitivity scenarios at the pooled treated runs’ observed minimum (*L*_1_,_min_), 1st percentile (*L*_1_*_,p_*_01_), and 5th percentile (*L*_1_*_,p_*_05_). Linear-scale heavy-chain intensity-gain ratios were computed from baseline (*A*_0_*, B*_0_) and treated (*A*_1_*, B*_1_) log_2_ protein intensities as Δ*M*_B_*/*Δ*M*_A_ = (2*^B^*^1^ − 2*^B^*^0^ )*/*(2*^A^*^1^ − 2*^A^*^0^ ) on the MS instrument scale. In the Shapiro HAP1 knockouts [25], all 15,130 coordinate-mapped WT ligands were cross-classified both by N-terminal start coordinate (≤ 35 vs. *>* 35 AA) × gene-level signal-peptide status and by exact peptide interval containment strictly inside curated UniProt signal-peptide cleavage spans (*n* = 102) versus mature-chain segments downstream on the same proteins (*n* = 747). For post-IFN-*γ* persistence across *N* = 6,998 baseline observations, within-cohort *z*-standardized nine-feature RidgeCV models (baseline HLA-I MS intensity, full baseline replicate detection, parent-protein abundance, predicted MHC affinity, HLA-B locus assignment, hydrophobic and acidic C-termini, central P4–P7 proline, and 9-mer length) were evaluated leave-one-background-out across overall, baseline-intensity tercile, and gene-disjoint strata alongside single-predictor comparators, training on *L*_1_*_,p_*_01_-imputed post-treatment intensity (*Ĩ*_1_) for retention and high-occupancy persistence and on *L*_1_*_,p_*_01_-imputed log_2_ fold change (*Ĩ*_1_ − *I*_0_) for durability (retained with Δ log_2_ ≥ median_surv_ − 1).

### Quantification and statistical analysis

Regularization hyperparameters (*L*_2_ logistic penalty *C* ∈ {10^−3^*, . . . ,* 10^2^} after outer-training standardization and thin-SVD isometric projection when *d >* 250, defaulting to *C* = 1 when inner folds are degenerate; nested vs. fixed *C* = 0.1 verified across 20 depth-subsampling draws (*M* = 25–2,000 peptides, Figure S5B); RidgeCV *α* grid for continuous targets) were selected inside outer training splits leaving out entire lineages, studies, organoids, or patients. Out-of-lineage drug-resistance ranking on SK-Mel-28 (2 pathway-inhibited wt responder runs among 8 total runs) was summarized by the conditional one-sided Mann–Whitney rank probability 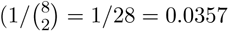 two-sided *P* = 0.0714) alongside time-matched mock-adjusted difference-in-differences. Multiple-hypothesis testing across gene sets or motif backgrounds used the Benjamini–Hochberg false discovery rate (FDR *q*-value). All *P*-values (two-sided unless explicitly noted above), sample sizes (*N* patients/genes, *n* biological replicates/contrasts), clustering structures, and automated numerical consistency checks (58*/*58 passed) are reported in the text, figure legends, and Supplementary Information.

