## Supplement for "HLA-I immunopeptidome shifts reveal shared antigen-processing responses across human genotypes"

[*]Co-corresponding authors; Lead contact: Amir Asiaee (amir.asiaeetaheri@vumc.org)


Code and reproducible walkthroughs: https://github.com/AsiaeeLab/hlai-shift-sensing

#### S1 Replicate Disattenuation and Multiplicity-Matched Sibling Nulls

A foundational quantitative-proteomics question is whether the modest share of surviving peptide log fold-change variance explained by whole-cell parent-protein log fold changes ($R^2_{\text{raw}} = 0.4\%$–$15.6\%$ across eight paired perturbation contrasts in seven background–perturbation settings; Table S7) could arise from mass-spectrometric replicate noise in $\Delta \log_2 \text{Pep}$ or $\Delta \log_2 \text{Prot}$ (classical errors-in-variables attenuation), or whether the observed $> 2$-fold within-gene range among sibling peptides of multi-ligand genes could be inflated by order-statistic multiplicity ($\max_{p \in g} \Delta \log_2 \text{Pep}_p - \min_{p \in g} \Delta \log_2 \text{Pep}_p$ grows with peptide multiplicity $k_g$ per gene).

To evaluate both possibilities as sensitivity checks from biological replicates, let $s^2_{0i}$ and $s^2_{1i}$ denote the empirical within-condition sample variances across the $n_{0i}$ control and $n_{1i}$ treated biological replicates of surviving peptide $i$, so the squared standard error of $\Delta \log_2 \text{Pep}_i = \bar{y}_{1i} - \bar{y}_{0i}$ is $s^2_{\Delta,i} = s^2_{1i}/n_{1i} + s^2_{0i}/n_{0i}$. Defining median-SE replicate reliability $\hat{\rho}_{\text{Pep}} = 1 - \text{median}_i(s^2_{\Delta,i})/\text{Var}(\Delta \log_2 \text{Pep})$ (clipped to $[0.1, 1]$) and analogously $\hat{\rho}_{\text{Prot}}$ across matched rows for whole-cell parent proteins, the median-SE linear-regression disattenuated sensitivity estimate is $R^2_{\text{disatt}} = \min(1, R^2_{\text{raw}}/(\hat{\rho}_{\text{Pep}}\hat{\rho}_{\text{Prot}}))$. Simultaneously, we simulated 500 Monte Carlo replicates under the null hypothesis that all $k_g$ surviving sibling peptides of gene $g$ share an identical true fold change $\mu_g$, differing by independent Gaussian replicate noise $\mathcal{N}(0, s^2_{\Delta,i})$ matched to each peptide's empirical standard error and each gene's multiplicity $k_g$.

Across replicate-level IFN-$\gamma$ perturbation datasets, $\Delta \log_2 \text{Pep}$ exhibited high median-SE replicate reliability ($\hat{\rho}_{\text{Pep}} = 84.4\%$–$98.7\%$), and disattenuated parent-protein $R^2_{\text{disatt}}$ spanned 1.2%–17.8% (Table S1 and Figure S1A; 3.8% disattenuated in TMT MEK-inhibited SKMEL5 [1]). Furthermore, observed $> 2$-fold sibling splits across the four replicate-level IFN-$\gamma$ contrasts exceeded multiplicity-matched Gaussian replicate-noise nulls by 2.5–13.2-fold (60.8% vs. 4.6% in UWB1.289, alongside 60.4%–66.7% in pulsed-SILAC Ma-Mel-63a [2]), compared with 18.1% under TGF-$\beta$ in A375 (simulated null mean 14.1%, 95th percentile 17.0%; Figure S1B) and 3.7% under binimetinib MEK inhibition in SKMEL5.

#### S2 MONTE Primary LUAD Confounder, Instrumental-Variable, and Within-Allele Controls

We performed four econometric and immunogenetic sensitivity analyses across the $N = 10$ primary human lung adenocarcinomas in the Abelin MONTE cohort (MSV000090437) [3], alongside a dynamic K-$\varepsilon$-GG follow-up test in SKMEL5 [1] (Tables S2, S8, and Figure S2):

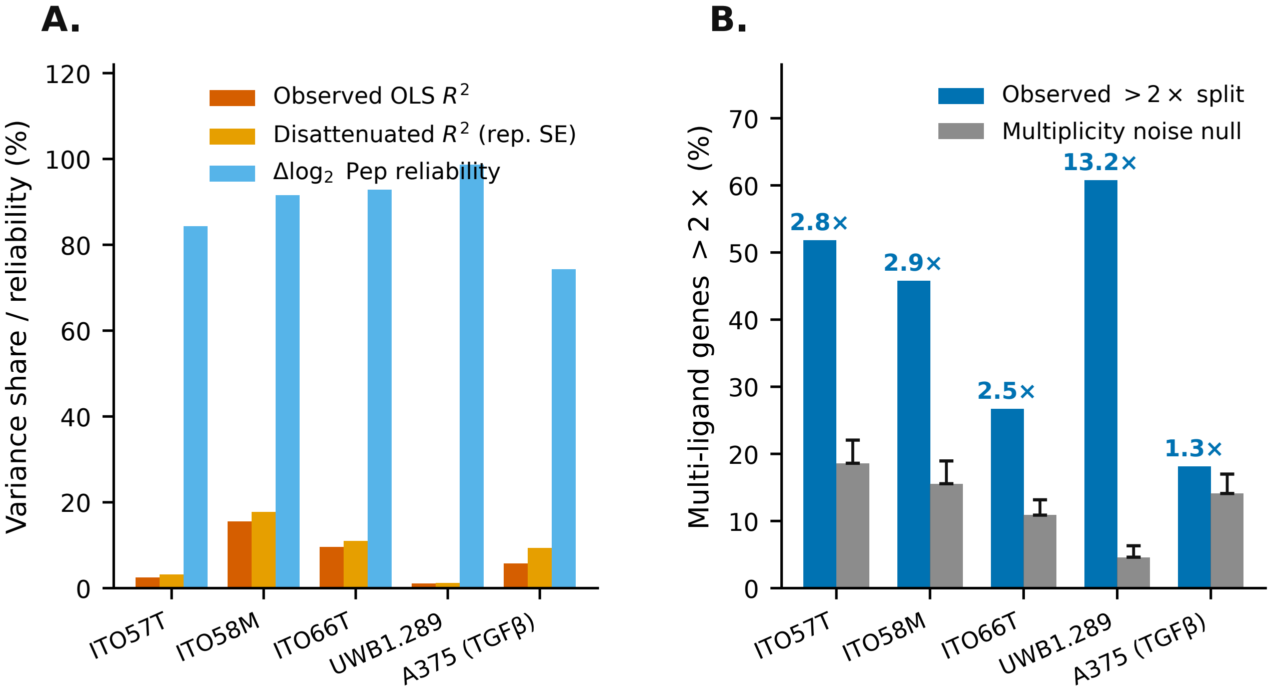


**Figure S1. Replicate noise-ceiling disattenuation and multiplicity-matched Monte Carlo sibling-split nulls.** **A.** Observed parent-protein $R^2$ (vermilion), errors-in-variables disattenuated $R^2$ accounting for replicate variance in both proteome and immunopeptidome (gold), and empirical replicate reliability of $\Delta \log_2 \text{Pep}$ (sky blue). **B.** Observed percentage of multi-ligand parent genes ($\geq 2$ surviving peptides) exhibiting $> 2$-fold sibling divergence (blue) versus multiplicity- and SE-matched Monte Carlo replicate-noise nulls (gray bars with 95th-percentile upper error bars; fold-excess annotated above bars).

**Table S1. Replicate reliability, errors-in-variables disattenuated $R^2$, and multiplicity-matched sibling-divergence nulls across replicate-level paired perturbation datasets.**

| Background (Pert.) | $\hat{\rho}_{\text{Pep}}$ | $\hat{\rho}_{\text{Prot}}$ | Raw $R^2$ | Disatt. $R^2$ | Multi-genes | Obs. $> 2\times$ split | Noise null (95%ile) |
|---|---|---|---|---|---|---|---|
| ITO57T (IFN-$\gamma$) | 84.4% | 95.2% | 2.5% | 3.2% | 195 | 51.8% | 18.6% (22.1%) |
| ITO58M (IFN-$\gamma$) | 91.5% | 95.9% | 15.6% | 17.8% | 190 | 45.8% | 15.6% (18.9%) |
| ITO66T (IFN-$\gamma$) | 92.8% | 94.3% | 9.6% | 11.0% | 266 | 26.7% | 10.9% (13.2%) |
| UWB1.289 (IFN-$\gamma$) | 98.7% | 90.6% | 1.1% | 1.2% | 301 | 60.8% | 4.6% (6.3%) |
| A375 (TGF-$\beta$) | 74.3% | 82.6% | 5.7% | 9.4% | 259 | 18.1% | 14.1% (17.0%) |
| SKMEL5 (100 nM MEKi) | 87.9% | 92.4% | 3.1% | 3.8% | 273 | 3.7% | — (raw mRNA $R^2 = 6.2\%$) |

1. **Control for parent-protein lysine (K) residue density**: Because anti-K-$\varepsilon$-GG antibodies enrich tryptic diglycine-modified lysines, proteins with more lysines carry greater chemical opportunity for modification. Including $\log_2(1 + N_{\text{Lys}})$ alongside $\log_2(\text{MW})$ across $N = 7{,}594$ proteins left the K-$\varepsilon$-GG ubiquitylation partial association unchanged ($\beta_{\text{std}} = +0.199, p = 1.29 \times 10^{-76}$ for HLA-I; $\beta_{\text{std}} = +0.044, p = 1.38 \times 10^{-3}$ for HLA-I − HLA-II; Table S2).

2. **Post-intersection two-way Gauss–Seidel demeaning, two-way clustering, repeated-proteome 2SLS sensitivity, and dynamic K-$\varepsilon$-GG comparison**: Removing gene and patient fixed effects via alternating projections after restricting to complete observations ($N = 9{,}910$ pairs across 1,786 genes profiled by both serial flow-through [FT] and independent non-depleted [noIP] proteomes) and computing Cameron–Gelbach–Miller two-way (gene + patient) clustered standard errors yielded $\beta_{\text{Prot}} = +0.0684$ and $\beta_{\text{Ub}} = +0.0565 \pm 0.0168$ (normal-reference $p = 8.0 \times 10^{-4}$; small-cluster $t_9$ reference $p = 0.0085$). Instrumenting noIP whole-cell protein abundance with same-tumor FT protein abundance via two-stage least squares (residualized cross-workflow correlation $r = 0.824$) yielded $\beta_{\text{Prot,IV}} = +0.088$ and $\beta_{\text{Ub,IV}} = +0.046$ as a repeated-proteome measurement sensitivity check. Dynamic drug-induced $\Delta \log_2 \text{Ub}$ under 100 nM binimetinib in SKMEL5 ($n = 429$ peptides, 193 genes) gave $\beta_{\text{std}} = -0.196$ (gene-clustered $p = 0.269$; Table S6).

3. **Within-exact-4-digit-HLA-allele ERAP1 length association**: Demeaning mean presented peptide length and tumor ERAP1 abundance within all 16 exact 4-digit HLA-I alleles shared across $\geq 2$ LUAD patients ($N = 35$ allele–patient pairs) confirmed that higher endogenous ERAP1 associates with shorter assigned ligands of the exact same HLA allotype ($r = -0.745$; patient-clustered $p = 2.22 \times 10^{-4}$; exact 10! whole-patient ERAP1 permutation $p = 0.00233$; Figure S2A).

4. **Leave-one-tumor-out jackknife and purity/immune controls**: Across all 10 nine-tumor jackknife subsets, APPM core–breadth correlation spanned $+0.675 \leq r \leq +0.783$ and ERAP1–length correlation spanned $-0.752 \leq r \leq -0.639$ (Figure S2B), while controlling for CPTAC tumor purity or ESTIMATE immune score preserved $r_{\text{partial}} = +0.726$ (partial-$r$ $t$-test with $\text{df} = 7$: $p = 0.0268$) and $+0.724$ ($\text{df} = 7$: $p = 0.0275$).

**Table S2. Lysine-residue-controlled multivariable PTM regressions across $N = 7{,}594$ human proteins in MONTE LUAD.**

| Predictor | HLA-I $\beta_{\text{std}}$ | HLA-I $p$ | HLA-II $\beta_{\text{std}}$ | HLA-II $p$ | (I−II) $\beta_{\text{std}}$ | (I−II) $p$ |
|---|---|---|---|---|---|---|
| $\log_2(\text{MW})$ | $+0.485$ | $3.1 \times 10^{-140}$ | $+0.192$ | $4.6 \times 10^{-20}$ | $+0.261$ | $3.2 \times 10^{-34}$ |
| $\log_2(1 + N_{\text{Lys}})$ | $-0.018$ | 0.301 | $-0.052$ | $1.88 \times 10^{-3}$ | $+0.026$ | 0.172 |
| Spectral abundance ($\log_2$) | $+0.351$ | $1.6 \times 10^{-168}$ | $+0.243$ | $1.2 \times 10^{-52}$ | $+0.107$ | $3.2 \times 10^{-13}$ |
| K-$\varepsilon$-GG Ub sites ($\log_2$) | $+0.199$ | $1.3 \times 10^{-76}$ | $+0.159$ | $1.1 \times 10^{-25}$ | $+0.044$ | $1.38 \times 10^{-3}$ |
| Phospho sites ($\log_2$) | $+0.089$ | $1.0 \times 10^{-16}$ | $-0.027$ | 0.031 | $+0.097$ | $5.8 \times 10^{-14}$ |
| Acetyl sites ($\log_2$) | $-0.004$ | 0.739 | $+0.167$ | $1.1 \times 10^{-24}$ | $-0.135$ | $5.0 \times 10^{-21}$ |
| Secretory / ER / Membrane | $-0.009$ | 0.365 | $+0.247$ | $1.2 \times 10^{-104}$ | $-0.202$ | $3.7 \times 10^{-67}$ |

### S3 Heavy-Chain Intensity-Gain Stoichiometry and External Cohort Validation

In ITO66T, relative log fold change $\Delta \log_2 \text{Prot}(\text{HLA-B} - \text{HLA-A}) = +0.950$ was positive ($+2.42$ vs. $+1.47$), yet HLA-B de novo share ratio ($1.11\times$) and same-protein $\Delta \log_2 \text{Pep}(\text{B} - \text{A})$ ($-0.048$) were muted. Inspecting baseline linear-scale protein-group intensities explained this behavior quantitatively (Tables S3, S9, and Figure S3A): ITO66T begins with a 10.2-fold baseline intensity deficit of HLA-B relative to HLA-A ($\log_2$ intensity 20.70 vs. 24.05), so even after a 5.4-fold increase, post-IFN-$\gamma$ HLA-B (23.12) remains 5.3-fold below HLA-A (25.52), and the linear-scale heavy-chain intensity-gain ratio $\Delta M_{\text{B}}/\Delta M_{\text{A}} = (2^{B_1} - 2^{B_0})/(2^{A_1} - 2^{A_0})$ is only $0.24\times$ (versus $1.17\times$ in ITO58M, where baseline A/B is $2.4\times$). External validation in untreated vs. IFN-$\gamma$ colorectal cancer PDOs [4, 5] and pulsed-SILAC Ma-Mel-63a melanoma [2] confirmed HLA-B $>$ HLA-A sibling divergence across 1,748 genes in CRC01, 858 genes in CRC04, 243 genes in CRC05, and 182 genes in Ma-Mel-63a 24 h, persisting after within-gene ANCOVA adjustment for baseline peptide intensity $\text{Pep}_0$ (Figure S3B).

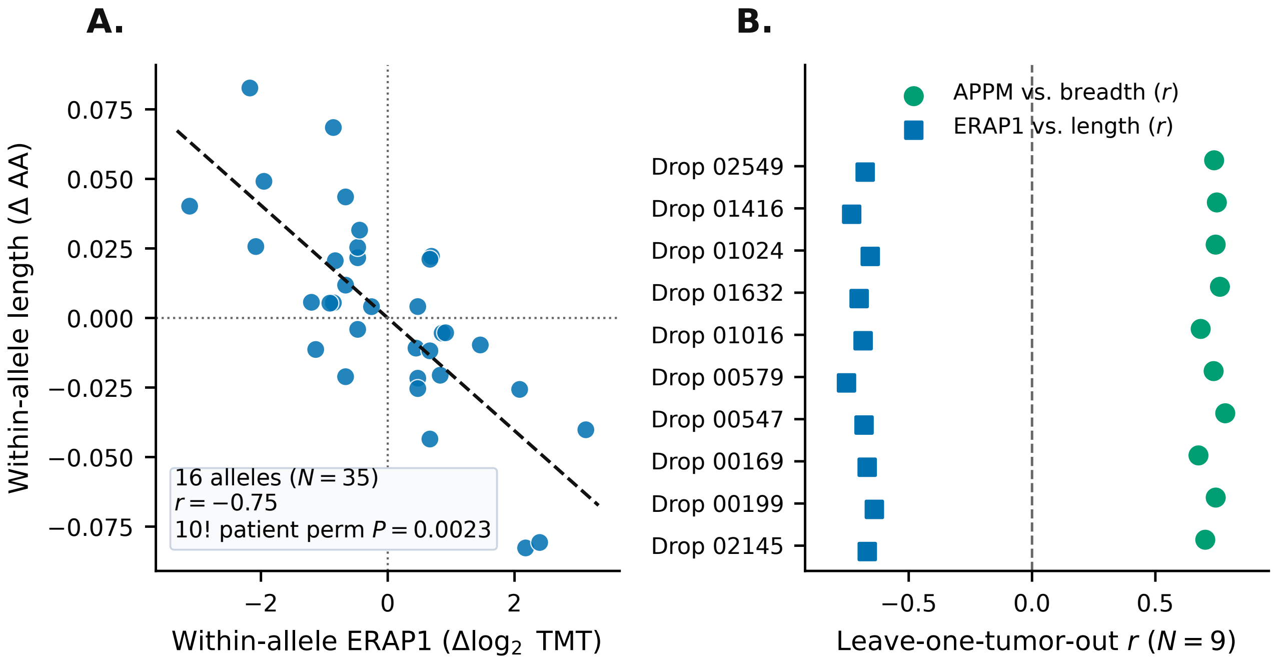


**Figure S2. Within-exact-HLA-allele ERAP1 trimming and leave-one-tumor-out jackknife stability in MONTE primary LUAD.** **A.** Within-allele demeaned mean peptide length versus within-allele demeaned tumor ERAP1 protein abundance across 16 shared 4-digit HLA-I alleles ($N = 35$ allele–patient pairs). **B.** Leave-one-tumor-out Pearson correlations (10 subsets of $N = 9$ tumors each) for independent non-depleted (noIP) APPM core proteome vs. HLA-I breadth (green circles) and tumor ERAP1 vs. mean peptide length (blue squares).

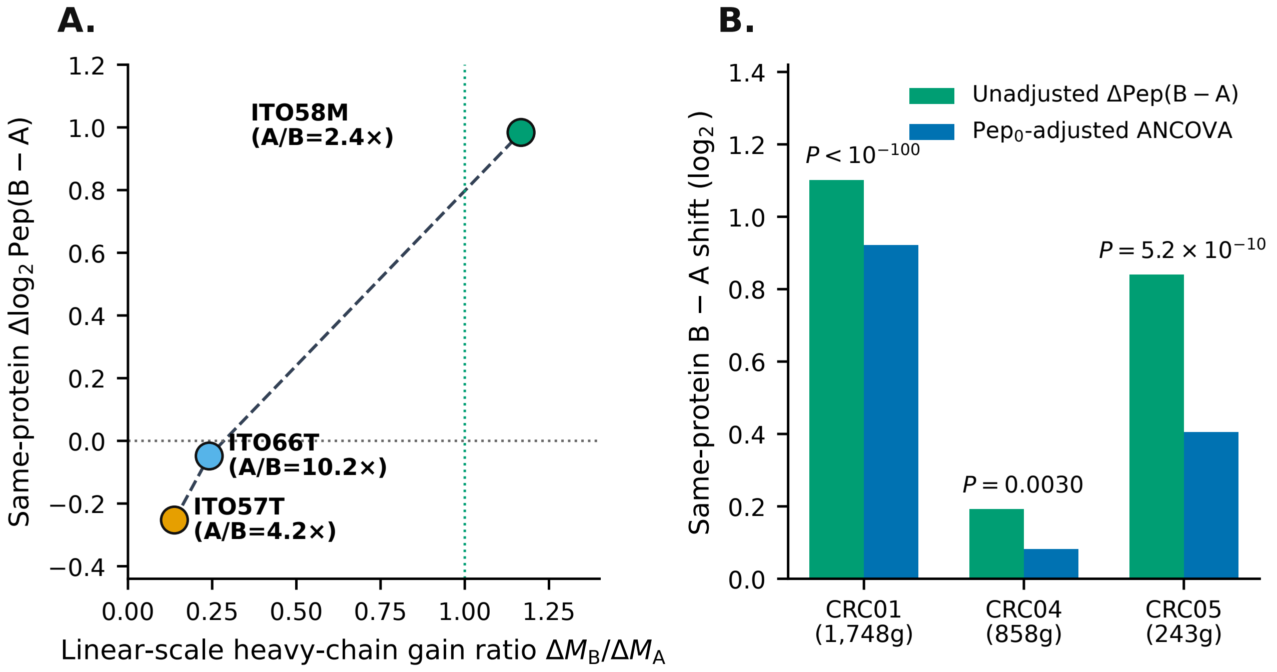


**Figure S3. Linear-scale heavy-chain intensity-gain ratios across MHC1-TIP PDOs and external validation in Newey colorectal organoids.** **A.** Monotonic relationship between linear-scale heavy-chain intensity-gain ratio $\Delta M_{\text{HLA-B}}/\Delta M_{\text{HLA-A}}$ and same-protein sibling divergence $\Delta \log_2 \mathrm{Pep(B - A)}$. **B.** Unadjusted (green) and baseline $\mathrm{Pep}_0$-adjusted within-gene ANCOVA (blue) same-protein HLA-B minus HLA-A divergence across external colorectal PDOs [4, 5].

**Table S3. Heavy-chain intensity-gain ratios in MHC1-TIP PDOs and external sibling validation in colorectal PDOs and pulsed-SILAC melanoma.**

| Dataset / Background | Base $\text{HLA-A}_0$ / $\text{B}_0$ | Base A/B fold | $\Delta M_{\text{B}}/\Delta M_{\text{A}}$ | Multi-locus genes | Raw $\Delta\text{Pep}_{\text{B}-\text{A}}$ | Adjusted / Wilcoxon $p$ |
|---|---|---|---|---|---|---|
| ITO57T (MHC1-TIP) | 25.74 / 23.66 | $4.23\times$ | $0.14\times$ | 27 | $-0.253$ | $p = 0.106$ |
| ITO66T (MHC1-TIP) | 24.05 / 20.70 | $10.19\times$ | $0.24\times$ | 90 | $-0.048$ | $p = 0.039$ |
| ITO58M (MHC1-TIP) | 25.32 / 24.06 | $2.39\times$ | $1.17\times$ | 61 | $+0.984$ | $p = 2.88 \times 10^{-8}$ |
| CRC01 (Newey ext.) | — | — | — | 1,748 | $+1.102$ | $+0.922$ ($4.7 \times 10^{-111}$) |
| CRC04 (Newey ext.) | — | — | — | 858 | $+0.192$ | $+0.082$ ($3.0 \times 10^{-3}$) |
| CRC05 (Newey ext.) | — | — | — | 243 | $+0.840$ | $+0.406$ ($5.2 \times 10^{-10}$) |
| Ma-Mel-63a 24 h (pSILAC ext.) | — | — | $2.43\times$[a] | 182 | $+0.688$ | $p = 8.91 \times 10^{-9}$ |

[a] In pulsed-SILAC Ma-Mel-63a Table 4, $2.43\times$ denotes the treated/control (M/H) newly synthesized fold-change ratio ($2^{2.40}/2^{1.12}$); raw Wilcoxon $p$-values apply to unadjusted $\Delta\text{Pep}_{\text{B}-\text{A}}$.

### S4 $2 \times 2$ Curated Signal-Peptide Dissection and Persistence Stratification

Cross-classifying all 15,130 sequence-mapped HAP1 wild-type baseline ligands (Shapiro HAP1 knockout atlas) by first-match N-terminal residue coordinate ($s_{\text{N}} \leq 35$ vs. $> 35$) and gene-level curated UniProt signal-peptide annotation showed that TAP-independent sparing in *TAP1* and *TAP2* knockouts concentrates strongly in the quadrant combining a curated signal-peptide annotation with N-terminal 1–35 AA residence (Table S4 and Figure S4A–B), consistent with co-translational ER translocation of leader sequences [6, 7]. Restricting further to exact peptide interval containment strictly inside curated UniProt signal-peptide cleavage spans ($n = 102$) yielded 89.2% (91/102, $+4.87 \log_2$) retention in *TAP1*-KO and 83.3% (85/102, $+6.56 \log_2$) in *TAP2*-KO, versus 41.2% (308/747) and 18.9% (141/747) for mature-chain peptides downstream on the same signal-bearing proteins. Within-condition pooled 10–11-mer / 8–9-mer odds ratios confirmed opposing *ERAP1* (1.41) and tapasin/PLC (0.45 in *TAPBP* knockout) length profiles (Figure S4C). Tables S5, S10, and S13 and Figure S4D report overall, within-$\text{Pep}_0$-tercile (2,334 low, 2,330 middle, and 2,334 high ligands), and complete 12-row disjoint-gene LOBO persistence benchmarks across $N = 6{,}998$ baseline ligand observations.

**Table S4. $2 \times 2$ factorial signal-peptide dissection and secretory/ER/membrane topology-matched EMT attenuation in HAP1 *TAP1*/*TAP2* knockouts.**

**A. $2 \times 2$ positional ($s_{\text{N}} \leq 35$) $\times$ UniProt signal-peptide quadrant retention across $15{,}130$ mapped WT ligands**

| Positional $\times$ Topology Quadrant | WT $n$ | TAP1 ret. | TAP1 med. $\Delta$ | TAP2 ret. | TAP2 med. $\Delta$ | ERAP1 ret. |
|---|---|---|---|---|---|---|
| N-term $s_{\text{N}} \leq 35$ & signal-peptide True (Signal leader) | 140 | **87.1**% | **+4.46** | **77.1**% | **+6.22** | 35.7% |
| N-term $s_{\text{N}} \leq 35$ & signal-peptide False (Cytosolic N-term) | 894 | 44.7% | $-0.97$ | 15.8% | $-1.74$ | 38.5% |
| Internal $s_{\text{N}} > 35$ & signal-peptide True (Mature ectodomain) | 720 | 39.6% | $-0.10$ | 17.2% | $+3.00$ | 32.5% |
| Internal $s_{\text{N}} > 35$ & signal-peptide False (Cytosolic internal) | 13,376 | 34.0% | $-1.32$ | 8.7% | $-2.74$ | 41.0% |

**B. *Hallmark EMT* sparing before vs. after secretory/ER/membrane topology matching (survivor pair mean $\Delta \log_2$)**

| Knockout | Unmatched $\Delta$ | Matched $\Delta$ | Matching stratum |
|---|---|---|---|
| *TAP1* knockout | $+1.30$ | $+0.34$ | Matched on UniProt secretory/ER/membrane topology |
| *TAP2* knockout | $+4.24$ | $+0.23$ | Matched on UniProt secretory/ER/membrane topology |

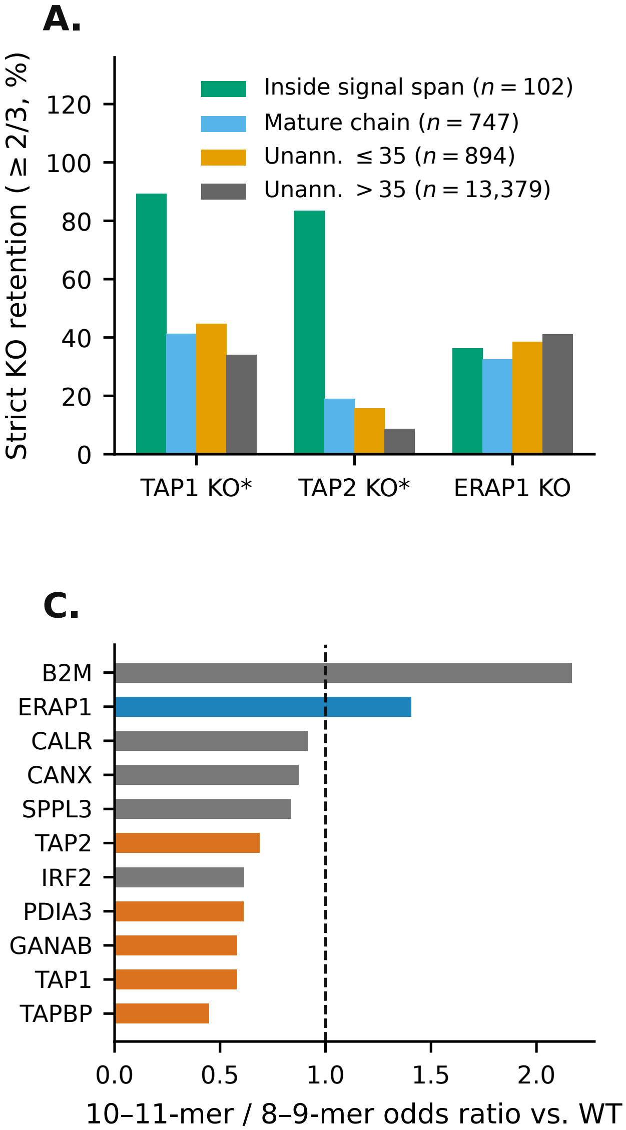


**Figure S4. HAP1 exact signal-peptide cleavage-span audit, within-condition length odds ratios, and within-tercile persistence stratification.** **A–B.** Strict KO retention ($\geq 2$ of 3 replicates, **A**) and survivor median $\Delta\log_2$ intensity (**B**) across exact UniProt signal-peptide cleavage-span categories in same-batch *TAP1* and *TAP2* knockouts versus negative-control *ERAP1* knockout: peptides strictly inside curated signal spans ($n = 102$), mature-chain peptides downstream on the same proteins ($n = 747$), unannotated N-terminal $\leq 35$ AA ($n = 894$), and unannotated internal $> 35$ AA ($n = 13{,}379$; 8 cleavage-junction-straddling peptides out of 15,130 mapped WT ligands excluded from strict span comparisons). **C.** Within-condition pooled 10–11-mer / 8–9-mer odds ratio relative to WT across all 11 APPM knockouts. **D.** Mean LOBO fold-change durability AUROC stratified within low, middle, and high baseline $\mathrm{Pep}_0$ terciles.

**Table S5. Within-$\mathrm{Pep}_0$-tercile persistence AUROC and disjoint-gene cross-tissue transfer (training genes excluded from test set).**

| Evaluation stratum | Endpoint | Test ligands (genes) | Floor-imp. ridge | Baseline $\mathrm{Pep}_0$ | Intracellular $\mathrm{Prot}_0$ |
| --- | --- | --- | --- | --- | --- |
| Low $\mathrm{Pep}_0$ tercile (4-bg mean) | Durability | 2,334 | **0.617** | 0.513 | 0.396 |
| Middle $\mathrm{Pep}_0$ tercile (4-bg mean) | Durability | 2,330 | **0.623** | 0.536 | 0.415 |
| High $\mathrm{Pep}_0$ tercile (4-bg mean) | Durability | 2,334 | **0.600** | 0.493 | 0.433 |
| Middle $\mathrm{Pep}_0$ tercile (4-bg mean) | Retention | 2,330 | **0.679** | 0.613 | 0.448 |
| Disjoint-gene PDO → UWB1.289 | High-persist. | 1,294 (921 unseen) | **0.863** | 0.860 | 0.543 |
| Disjoint-gene Non-ITO58M → ITO58M | Retention | 389 (339 unseen) | **0.744** | 0.640 | 0.304 |

### S5 Follow-up Cohort Provenance, Locus Decomposition, Continuous Program Limits, and Temporal Trajectories

To evaluate cross-intervention, drug-resistance, and temporal distributional hypotheses, we curated and verified two public follow-up melanoma cohorts:

- **Stopfer et al., PNAS 2022 (PMC9894220 / PXD029860 / GSE185284)** [1]: Six human melanoma lines (SKMEL5, SKMEL28, SKMEL2, IPC298, A375, RPMI7951) profiled by HipMHC TMT HLA-I immunopeptidomics across 72 h in vitro MEKi/BRAFi perturbations and 1–5-day xenografts (319,406 curated peptide observations across 143 sample labels). Provenance review established two design properties enforced throughout our analysis: (i) matched RNA-seq (GSE185284, sharing DMSO controls with GSE144373), TMT global proteome (5,182 genes), and TMT K-$\varepsilon$-GG ubiquitylome (702 genes) were acquired only in SKMEL5; and (ii) TMT channel assignment placed DMSO in lower channels and drug in upper channels within each plex, and cross-platform evaluation combined 11 TMT MEKi positives with 8 pulsed-SILAC Mock controls ($n = 19$) tested on 8 unseen SK-Mel-28 entries and all 14 non-training pulsed-SILAC entries.

- **Bernhardt et al., Frontiers in Immunology 2025 (PMC11744270 / PXD054097)** [2]: 85,411 pulsed-SILAC HLA-I peptide observations across 28 pulse-labeled table entries in Ma-Mel-63a (IFN-$\gamma$, trametinib, vemurafenib+cobimetinib, Mock DMSO; with Ma-Mel-63a DMSO reference runs shared between published Tables 7 and 9 and late Mock acquired at 72 h), UKE-Mel-105b (trametinib, Mock DMSO), MAPK-sensitive SK-Mel-28 wt (vemurafenib+cobimetinib, Mock DMSO), and double-resistant SK-Mel-28 dr (vemurafenib+cobimetinib, Mock DMSO). Inspecting the deposited full-text methods (PMC11744270) identified and corrected swapped SILAC label polarity in published Table 4 (Ma-Mel-63a IFN-$\gamma$, where Medium = IFN-$\gamma$ and Heavy = Control, whereas published Tables 7–11 used Heavy = Drug and Medium = DMSO), verified MS-isobaric $I = L$ harmonization across all 35 contrasts (PosAA180 0.916 LOLO / 0.788 LOSO; Anchor40 0.948 / 0.560, addressing $I/L$ in Table 4 vs. $I \rightarrow L$ in Tables 7–11), reconciled UKE-Mel-105b deposited Table 8 peptide assignments to *HLA-B*35:01* (400 unique 9-mers; *HLA-B*25:01* has 0 IPD-IMGT/HLA records, leaving zero shared four-digit HLA alleles with SK-Mel-28 [*HLA-A*11:01, B*40:01, C*03:03, C*03:04*]), unified shared 9-mer denominators (869/3,167 in contrast-eligible resistance Tables 7–11 [877 under $I = L$] vs. 961/3,490 across all curated tables), and verified both time-matched mock-adjusted difference-in-differences (+9.860 at 24 h and +7.878 at 72 h in database coding; +10.182 and +7.761 under $I = L$) and unseen-9-mer-only SK-Mel-28 transfer (AUROC = 1.000 after deleting all 877 training-shared $I = L$ 9-mers).

Decomposing the 20 strictly donor-specific allele-annotated paired perturbation contrasts across 10 lineages showed that shifting presentation share across the three classical HLA-I loci ($\Delta w_{\mathrm{A,B,C}}$, computed as fractions of total 9-mer intensity with unassigned mass as the complement) achieved LOLO AUROC = 0.889, compared against 0.566 within HLA-A alone, 0.364 within HLA-B alone, and 0.758 for a separately fitted whole-repertoire PosAA180 model across those 20 contrasts (Figure S5C and Table S6A). Removing top training source genes (0%–50%) and varying random 9-mer sampling depth ($M$ = 25–2,000, comparing nested vs. fixed $C = 0.1$) confirmed diffuse repertoire redundancy (Figure S5A–B). Temporally, pulsed-SILAC PosAA180 compositional shifts grew from $\|\Delta q\|_2 = 0.156$ at 24 h to 0.223 at 48–72 h in MAPK-sensitive lines (and melanoma differentiation antigen [MDA] presentation share rose from +0.08 percentage points at 24 h across 4 binimetinib xenograft groups to +0.74 percentage points at 72 h in those matched binimetinib groups, and +1.10 percentage points across all 9 day-3 xenograft groups), while double-resistant SK-Mel-28 dr exhibited an off-axis shift ($\|\Delta q\|_2 = 0.208$ at 72 h vs. 0.063 in matched 72 h SK-Mel-28 dr Mock and 0.092 pooled late Mock) ranked below treated wt by both the PosAA180 and MDA scores (Figure S5D). Continuous cross-lineage LOLO ridge regression of bulk *Hallmark IFN-$\gamma$ Response* and *Hallmark E2F Targets* mixed RNA/proteome fold-change magnitudes across 13 multi-omic contrasts (11 lineages) yielded MSE ratios of 1.122–2.582 (Table S6B).

### S6 Extended Multi-Cohort Statistical Tables

Tables S7–S10 provide the complete per-background elasticity, MONTE multi-omic regression, inflammatory censoring and heavy-chain gain, and leave-one-background-out persistence benchmarks referenced in the main text.

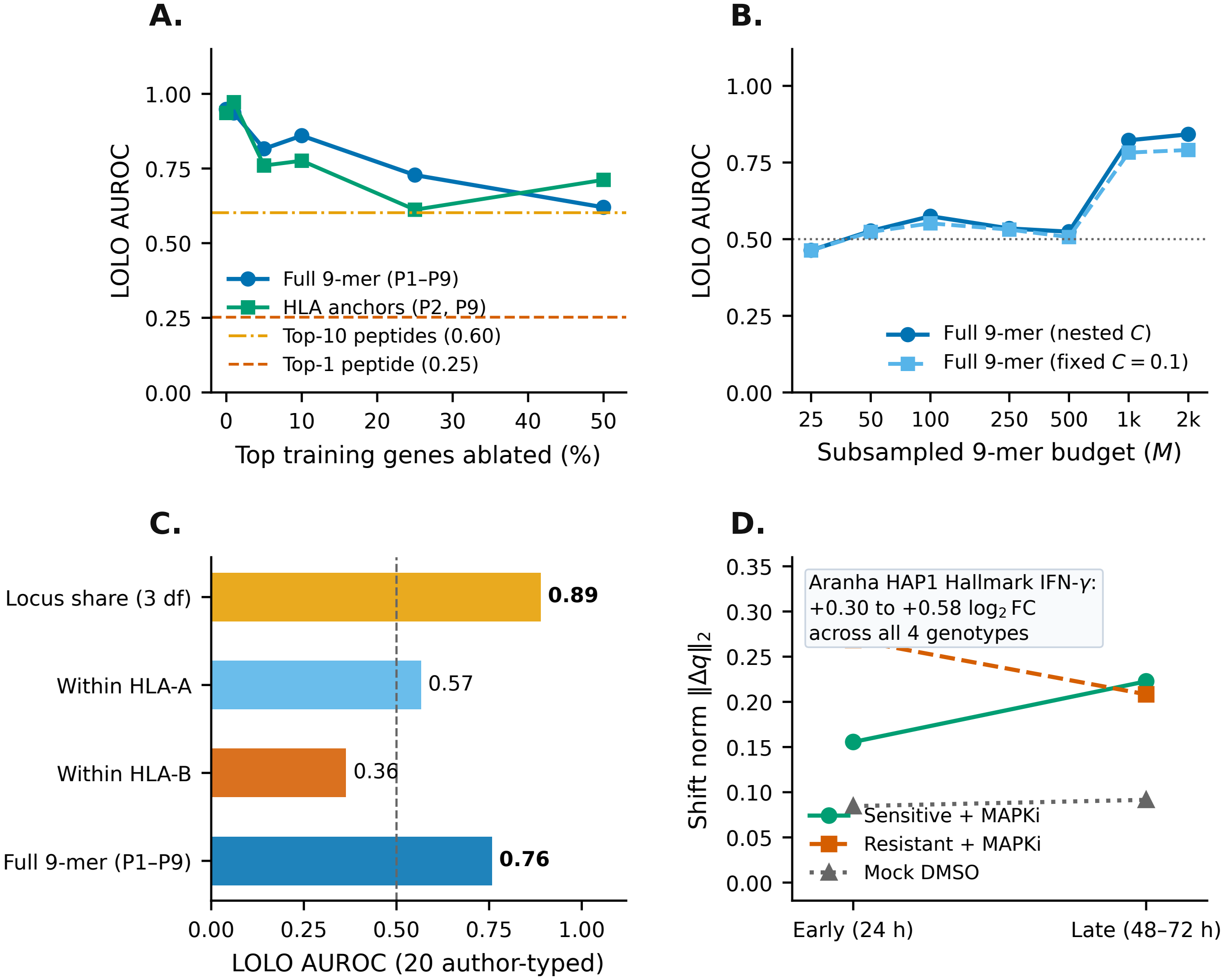


**Figure S5. Distributed gene-ablation redundancy, sampling depth, donor-specific locus decomposition, and temporal trajectories.** **A.** Leave-one-lineage-out (LOLO) AUROC of PosAA180 (blue) and Anchor40 (green) after ablating the top 0%–50% of observed source genes prior to renormalization, compared against Top-10 (0.602) and Top-1 (0.252, absent in 34/35 contrasts) peptide marker panels. **B.** Sample-complexity scaling of PosAA180 LOLO AUROC across subsampled 9-mer budgets $M = 25$ to 2,000 comparing nested inner-CV penalty selection (solid dark blue) against fixed $C = 0.1$ (dashed light blue). **C.** LOLO AUROC across 20 author-typed donor-specific contrasts (10 lineages) comparing classical locus-share shifts ($\Delta w_{\mathrm{A,B,C}}$, 0.889), within-HLA-A (0.566), within-HLA-B (0.364), and whole-repertoire PosAA180 (0.758). **D.** Temporal amplification of PosAA180 shift magnitude ($\|\Delta q\|_2$) from 24 h to 48–72 h in pulsed-SILAC MAPK-sensitive lines (green), resistant SK-Mel-28 dr (vermilion), and Mock DMSO (gray), with matched PXD085506 DIA proteome *Hallmark IFN-$\gamma$* induction ($+0.30$ to $+0.58$ $\log_2$ across all four HAP1 genotypes [8]) annotated.

**Table S6. Summary of follow-up dynamic ubiquitylation, donor-specific locus-share decomposition, and continuous cross-lineage program regression benchmarks.**

| **A. Follow-up dynamic K-$\varepsilon$-GG test (SKMEL5 MEKi) and donor-specific locus decomposition ($20$ contrasts, $10$ lineages)** | | | | |
| --- | --- | --- | --- | --- |
| **Benchmark / component** | **Sample size** | **Primary estimate** | **Secondary / $p$** | **Interpretation** |
| SKMEL5 dynamic $\Delta \log_2 \text{Ub} \rightarrow \Delta \log_2 \text{Pep} \mid \Delta \log_2 \text{Prot}$ | 429 peps (193 genes) | $\beta_{\text{std}} = -0.196$ | $p = 0.269$ ($R^2 = 5.1\%$) | Imprecise bulk Ub slope |
| Between-HLA-locus share shift ($\Delta w_{\text{A,B,C}}$, 3 shares) | 20 contrasts (10 lin.) | **0.889** | — | Locus-share reallocation |
| Within-HLA-A / Within-HLA-B PosAA180 only | 20 contrasts (10 lin.) | 0.566 / 0.364 | — | Sub-repertoire motif alone |
| Whole-repertoire PosAA180 ($9 \times 20$ shift) | 20 contrasts (10 lin.) | 0.758 | 0.948 (35 contrasts) | Whole-repertoire model |
| **B. Cross-lineage LOLO continuous Hallmark RNA/proteome fold-change regression ($13$ paired multi-omic contrasts, $11$ lineages)** | | | | |
| **Target program & representation** | **Contrasts (Lineages)** | **LOLO Pearson $r$** | **Two-sided $p$** | **Rel. MSE vs. train mean** |
| *Hallmark IFN-$\gamma$ Response* — Coarse96 | 13 (11) | $-0.160$ | 0.603 | 1.122 |
| *Hallmark IFN-$\gamma$ Response* — PosAA180 | 13 (11) | $-0.349$ | 0.243 | 1.986 |
| *Hallmark E2F Targets* — Coarse96 | 13 (11) | $-0.168$ | 0.583 | 2.582 |
| *Hallmark E2F Targets* — PosAA180 | 13 (11) | $-0.296$ | 0.325 | 1.136 |

**Table S7. Pointwise proteome–peptidome perturbation elasticity and same-protein sibling divergence across eight contrasts in seven background–perturbation settings.**

| **Background & perturbation** | **Quantified peptides** | **Slope $\beta_{\text{Prot}}$** | **Raw / Disatt. $R^2$** | **Sibling $> 2\times$ split (Null)** |
| --- | --- | --- | --- | --- |
| ITO57T colorectal PDO (IFN-$\gamma$, Astral DDA/DIA; PXD065279) | 1,281 | 0.557 | 2.5% / 3.2% | 51.8% (18.6% null) |
| ITO58M colorectal PDO (IFN-$\gamma$, Astral DDA/DIA; PXD065279) | 1,339 | 1.058 | 15.6% / 17.8% | 45.8% (15.6% null) |
| ITO66T colorectal PDO (IFN-$\gamma$, Astral DDA/DIA; PXD065279) | 1,612 | 0.746 | 9.6% / 11.0% | 26.7% (10.9% null) |
| UWB1.289 ovarian carcinoma (IFN-$\gamma$, LFQ; PXD006939) | 1,566 | 0.361 | 1.1% / 1.2% | 60.8% (4.6% null) |
| Ma-Mel-63a melanoma (IFN-$\gamma$ 24 h / 72 h, pSILAC; PXD054097) | 2,054 / 1,917 | 0.210 / 0.370 | 0.4% / 1.7% (raw) | 60.4% / 66.7% (pSILAC) |
| A375 melanoma (TGF-$\beta$, non-inflammatory DIA; PXD065279) | 1,580 | 0.508 | 5.7% / 9.4% | 18.1% (14.1% null) |
| SKMEL5 melanoma (100 nM binimetinib MEKi, TMT; PXD029860) | 1,487 | 0.161 | 3.1% / 3.8% | 3.7% (raw mRNA $R^2 = 6.2\%$) |

**Table S8. Multi-omic differential class routing, two-way demeaned ubiquitylation panels, and in vivo APPM readout across 10 primary LUAD tumors (MONTE cohort).**

| **A. Baseline multivariable differential routing ($\log_2(1 + N_{\text{HLA-I}}) - \log_2(1 + N_{\text{HLA-II}})$, $N = 7{,}594$ proteins, without lysine term)** | | | | |
|---|---|---|---|---|
| **Predictor** | **Biological compartment / role** | **Std. $\beta$ (HC3 SE)** | **$t$-stat** | **Two-sided $p$** |
| $\log_2$(MW) | Polypeptide length / source capacity | +0.282 (0.015) | +19.27 | $8.26 \times 10^{-81}$ |
| Spectral abundance ($\log_2$) | Steady-state protein pool size | +0.107 (0.015) | +7.33 | $2.56 \times 10^{-13}$ |
| K-$\varepsilon$-GG Ub sites ($\log_2$) | Ubiquitylation modification density | +0.045 (0.014) | +3.21 | $1.33 \times 10^{-3}$ |
| Phospho sites ($\log_2$) | Nuclear / cytosolic signaling pool | +0.098 (0.013) | +7.61 | $3.08 \times 10^{-14}$ |
| Acetyl sites ($\log_2$) | Mitochondrial / histone / vesicular pool | −0.131 (0.014) | −9.35 | $1.11 \times 10^{-20}$ |
| Secretory / ER / Membrane | Luminal / surface entry topology | −0.205 (0.011) | −18.20 | $1.85 \times 10^{-72}$ |
| **B. Pre-intersection sample-median/gene-centered within-gene across-patient panel ($\widetilde{\text{Pep}}_{gp} = \beta_{\text{Prot}}\widetilde{\text{Prot}}_{gp} + \beta_{\text{Ub}}\widetilde{\text{Ub}}_{gp}$)** | | | | |
| **Class & workflow** | **Pairs (Genes)** | **$\beta_{\text{Prot}}$ (gene-clust. $p$)** | **$\beta_{\text{Ub}}$ (gene-clust. $p$)** | **Sign-flip $p$ (Ub)** |
| HLA-I (FT / noIP) | 10,003 (1,844) / 10,056 (1,816) | +0.068 / +0.059 ($< 5 \times 10^{-7}$) | +0.042 (0.013) / +0.046 (0.0122)[‡] | 0.076 / 0.031 |
| HLA-II (FT / noIP) | 2,700 (942) / 2,538 (874) | +0.070 (0.018) / +0.037 (0.13) | +0.059 (0.14) / +0.065 (0.15) | 0.045 / 0.074 |
| **C. In vivo tumor APPM breadth & within-exact-4-digit-HLA-allele ERAP1 length association ($N = 10$ LUADs)** | | | | |
| **Machinery association** | **Design / control** | **Pearson $r$ ($p$)** | **Perm. / clust. $p$** | **Jackknife $r$ range** |
| APPM core vs. $\log_2$(HLA-I breadth) | noIP / FT ($N = 10$ tumors) | +0.729 (0.017) / +0.761 (0.010) | 0.010 / 0.010 | [+0.675, +0.783] |
| APPM core vs. $\log_2$(HLA-I breadth) | Partial $\mid$ Purity / ImmuneScore (df = 7) | +0.726 (0.027) / +0.724 (0.028) | — | — |
| ERAP1 vs. mean HLA-I peptide length | noIP / FT ($N = 10$ tumors) | −0.678 (0.031) / −0.609 (0.062) | 0.028 / 0.059 | [−0.752, −0.639] |
| ERAP1 vs. within-allele peptide length | 16 shared 4-digit alleles ($N = 35$) | −0.745 (0.0023 pt-perm.) | $2.22 \times 10^{-4}$ (pt-cl.) | — |

[‡]Exact post-intersection Gauss–Seidel two-way demeaning on the complete $N = 9{,}910$ pair intersection (1,786 genes) with two-way (gene + patient) clustered SEs gives $\beta_{\text{Ub}} = +0.056 \pm 0.017$ (normal $p = 8.0 \times 10^{-4}$, $t_9$ small-cluster $p = 0.0085$).

**Table S9. Inflammatory detection-floor sensitivity, heavy-chain intensity-gain ratios, and four-platform same-protein HLA-B vs. HLA-A sibling divergence.**

| **Background (Platform)** | **E2F attr.** | **$\theta_{\text{surv}}$ / $\theta_{\text{LOD}}$** | **$\Delta M_{\mathbf{B}}/\Delta M_{\mathbf{A}}$** | **HLA-B ratio** | **Same-gene $\Delta\text{Pep}_{\mathbf{B-A}}$** | **Wilcoxon $p$ (% B>A)** |
|---|---|---|---|---|---|---|
| ITO57T (Astral DDA/DIA) | 8.3% | +0.177 / +0.260 | 0.14× | 0.58× | −0.253 ($n = 27$) | 0.106 (33.3%) |
| ITO66T[a] (Astral DDA/DIA) | 0.0% | +1.361 / +1.361 | 0.24× | 1.11× | −0.048 ($n = 90$) | 0.039 (37.8%) |
| ITO58M (Astral DDA/DIA) | 4.0% | +0.060 / +0.086 | 1.17× | 2.97× | +0.984 ($n = 61$) | $2.88 \times 10^{-8}$ (82.0%) |
| UWB1.289 (Orbitrap LFQ) | 46.2% | +0.478 / −0.527[†] | n.q.[b] | 2.76× | +1.242 ($n = 87$) | $2.67 \times 10^{-9}$ (83.9%) |
| CRC01 / CRC05 (Orbitrap ext.) | — | — | — | — | +1.102 (1,748) / +0.840 (243) | $4.73 \times 10^{-111}$ / $5.2 \times 10^{-10}$ |
| Ma-Mel-63a 24 h (pSILAC ext.) | — | — | 2.43×[c] | — | +0.688 ($n = 182$) | $8.91 \times 10^{-9}$ (70.3%) |

[a]ITO66T had five supported E2F source genes ($< 10$) and 10.2× lower baseline HLA-B than HLA-A intensity. [b]Collapsed paralogs. [†]Sign-sensitive under pooled treated-run detection-floor substitution (−0.022 at $L_{1,p01}$; +0.061 at $L_{1,p05}$). [c]pSILAC Table 4 M/H newly synthesized fold-change ratio ($2^{2.40}/2^{1.12}$); 72 h $\Delta\text{Pep}_{\text{B}-\text{A}} = +0.244$ ($n = 162, p = 0.082$).

**Table S10. Overall leave-one-background-out (LOBO) post-IFN-$\gamma$ antigen-persistence benchmarks ($N = 6{,}998$ baseline ligand observations).**

| Prioritization strategy ($t = 0$ only) | Retention | High-persist. | PDO→OvCa (95% CI) | Durability (Mid-$\text{Pep}_0$) | Top-20 |
| --- | --- | --- | --- | --- | --- |
| Floor-imputed 9-feature ridge (standardized) | **0.725** | **0.872** | 0.864 (0.847–0.878) | 0.588 (0.623) | **98.8**% |
| Baseline surface MS intensity ($\text{Pep}_0$ alone) | 0.703 | 0.869 | 0.861 (0.845–0.876) | 0.527 (0.536) | **98.8**% |
| MHCflurry predicted affinity (Aff alone) | 0.621 | 0.579 | 0.544 (0.519–0.567) | **0.635** (**0.638**) | 42.5% |
| Virtual ($\text{Prot}_0$ + Aff + Locus + Motif) | 0.572 | 0.576 | 0.579 (0.554–0.607) | 0.611 (0.615) | 56.2% |
| Unstratified pooled logit (confounded) | 0.635 | 0.862 | **0.868** (0.853–0.882) | 0.480 (0.501) | **98.8**% |
| Intracellular proteome abundance ($\text{Prot}_0$) | 0.455 | 0.512 | 0.556 (0.531–0.582) | 0.418 (0.415) | 60.0% |

High-persistence AUROC on ovarian ligands from genes unseen in colorectal organoid training ($N = 1{,}294$): 0.863 for ridge, 0.860 for $\text{Pep}_0$, and 0.543 for $\text{Prot}_0$; unrounded retention AUROC gain of ridge over $\text{Pep}_0$ is +0.021 (0.7246 vs. 0.7034), with mid-$\text{Pep}_0$-tercile gains of +0.066 (retention 0.613 to 0.679) and +0.087 (durability 0.536 to 0.623).

### S7 Kitagawa–Oaxaca Decomposition, Independent External Validation, Positional Anatomy, and Complete Comparator Tables

Tables S11–S14 and Figure S6 provide the complete exact symmetric Kitagawa–Oaxaca decomposition across all 35 paired contrasts, independent fixed-decoder external validation on Carré et al. [9] (PXD045265) and Aranha et al. [8] (PXD085470 / PXD085506), all 11 representation rows for same-era 2018 Newey unpaired versus paired organoid classification, all 12 gene-disjoint persistence rows with predicted MHC affinity and disjoint prevalence, and complete P1–P9 positional ablations alongside locus-stratified heatmaps, multi-allele HLA supertype convergence [10], and HLA-A/B/C affinity diagnostics.

**Table S11. Exact symmetric Kitagawa–Oaxaca locus-versus-motif decomposition (35 contrasts) and independent fixed-decoder external validation.**

| **A. Projection of frozen outer-fold Full (P1–P9) [PosAA180] decoders onto between-locus ($\Delta w\bar{\mu}$) and within-locus ($\bar{w}\Delta\mu$) components (35 contrasts)** | | | | | |
| --- | --- | --- | --- | --- | --- |
| **Assignment regime & coding** | **Split** | **Full** | **Between (% gap)** | **Within (% gap)** | **Max res.** |
| MHCflurry hard ($\leq 500$ nM), $I = L$ | LOLO | 0.916 | 0.924 (51.8%) | 0.864 (48.2%) | $5.9 \times 10^{-17}$ |
| MHCflurry hard ($\leq 500$ nM), $I = L$ | Strict LOSO | 0.788 | 0.780 (23.2%) | 0.796 (76.8%) | $5.9 \times 10^{-17}$ |
| MHCflurry soft (inv.-$\text{IC}_{50}$), $I = L$ | Strict LOSO | 0.788 | 0.788 (24.7%) | 0.788 (75.3%) | $9.0 \times 10^{-17}$ |
| MHCflurry hard ($\leq 500$ nM), DB | LOLO | 0.948 | 0.952 (52.6%) | 0.912 (47.4%) | $5.9 \times 10^{-17}$ |
| MHCflurry hard ($\leq 500$ nM), DB | Strict LOSO | 0.756 | 0.772 (26.1%) | 0.744 (73.9%) | $5.9 \times 10^{-17}$ |
| Refit assigned coverage only (1 df) | LOLO / LOSO | — | 0.496 / 0.168 | — | 0 |
| Refit conditional HLA-A/B/C (2 df) | LOLO / LOSO | — | **0.936** / **0.924** | — | 0 |
| **B. Independent external validation with frozen 35-contrast Full (P1–P9, $I = L$) decoder (intercept $b = -1.049$)** | | | | | |
| **External cohort & contrast** | **9-mers ($t_0 \to t_1$)** | $\Delta w_{\text{HLA-B}}$ | **Frozen score (Prob.)** | **Between-locus** | **Within-locus** |
| Carré ECN90 $\beta$-cell IFN-$\alpha$ (RepFreq) | 163 → 313 | +26.4 pp | +4.857 (0.992) | +3.353 (56.8%) | +2.552 (43.2%) |
| Carré ECN90 $\beta$-cell IFN-$\alpha$ (Presence) | 163 → 313 | +24.7 pp | +4.465 (0.989) | +5.130 | +0.383 |
| Carré ECN90 $\beta$-cell IFN-$\alpha$ (MS int.) | 241 → 241 | +30.3 pp | +0.963 (0.724) | −0.682 | +2.694 |
| Aranha HAP1 WT ± IFN-$\gamma$ (pooled) | 12,132 → 18,053 | −2.0 pp | −1.159 (+0.261[a]) | −0.624 | +0.514 (3/3 reps) |
| Aranha HAP1 *ERAP1*-KO ± IFN-$\gamma$ | 8,683 → 15,505 | +0.1 pp | −0.258 (+0.151[a]) | −0.072 | +0.862 (3/3 reps) |
| Aranha HAP1 *TAP1*-KO ± IFN-$\gamma$ | 2,760 → 20,513 | +16.9 pp | +**3.154** (0.959) | +2.560 | +1.643 (3/3 reps) |
| Aranha HAP1 *TAP2*-KO ± IFN-$\gamma$ | 1,056 → 5,247 | +1.7 pp (+18.8 C) | +**9.062** (1.000) | +3.703 | +6.407 (3/3 reps) |

[a] Score under zero-HAP1-allele-overlap $I = L$ decoder (removing training lines sharing any HAP1 allele; positive in 3/3 WT replicates: +0.203, +0.113, +0.361). Carré primary islets (PXD045211, 180 9-mers) lacked paired untreated donor baselines and were audited separately without synthetic baselines.

**Table S12. Complete 11-representation nested cross-validation benchmark of unpaired single-sample versus within-organoid paired classification in same-era 2018 Newey colorectal PDOs (IFN-$\gamma$ vs. trametinib, $n = 34$ biological observations).** Fixed-parameter single-sample P4–P7 4-class pair (Coarse96) balanced accuracy is 0.500 (Figure 1B); all rows below use inner-organoid nested penalty selection.

| Representation (residue positions & code tag) | Nested unpaired LOO BA | Nested unpaired AUROC | Paired LOO conc. | Paired worst PDO |
| --- | --- | --- | --- | --- |
| Yield & length nuisance (R0) | 0.556 | 0.726 | 0.938 | 0.750 |
| Bulge 4-class pairs, P4–P7 (Coarse96) | 0.594 | 0.729 | 0.984 | 0.938 |
| Bulge 4-class presence, P4–P7 (Count96) | 0.472 | 0.566 | 0.979 | 0.917 |
| Bulge 4-class $M = 500$ subsampled (Coarse96_M500) | 0.403 | 0.410 | 0.667 | 0.375 |
| Position-pooled 20-AA composition (AA20) | 0.594 | 0.868 | **1.000** | **1.000** |
| Bulge 20-AA residues, P4–P7 (Pos80) | **0.719** | 0.726 | 0.854 | 0.667 |
| HLA anchors only, P2, P9 (Anchor40) | 0.628 | 0.656 | 0.896 | 0.750 |
| Full 9-mer motif, P1–P9 (PosAA180) | 0.594 | 0.788 | 0.938 | 0.750 |
| Nonlinear RBF kernel on P1–P9 (R3) | 0.500 | 0.573 | 0.794 | 0.425 |
| Exact 9-mer sequence identity (R4) | 0.691 | 0.726 | 0.909 | 0.688 |
| Parent-gene presentation share (R5) | 0.688 | 0.771 | 0.750 | 0.500 |

**Table S13. Complete 12-row gene-disjoint post-IFN-$\gamma$ antigen-persistence benchmark across all three endpoints and four held-out backgrounds (training source genes excluded from test set).**

| Endpoint | Held-out bg | Peps (Genes) | Prev. | Ridge | Base MS | Pred. aff. | $\text{Prot}_0$ |
| --- | --- | --- | --- | --- | --- | --- | --- |
| Retention | ITO57T | 473 (403) | 0.941 | 0.665 | 0.684 | **0.732** | 0.488 |
| Retention | ITO58M | 389 (339) | 0.949 | 0.744 | 0.640 | **0.858** | 0.304 |
| Retention | ITO66T | 592 (273) | 0.958 | 0.674 | **0.683** | 0.539 | 0.463 |
| Retention | UWB1.289 | 1,294 (921) | 0.675 | **0.661** | 0.653 | 0.534 | 0.502 |
| High-persist. | ITO57T | 473 (403) | 0.495 | 0.845 | **0.861** | 0.575 | 0.515 |
| High-persist. | ITO58M | 389 (339) | 0.501 | **0.867** | 0.858 | 0.499 | 0.456 |
| High-persist. | ITO66T | 592 (273) | 0.407 | 0.906 | **0.939** | 0.508 | 0.548 |
| High-persist. | UWB1.289 | 1,294 (921) | 0.318 | **0.863** | 0.860 | 0.533 | 0.543 |
| Durability | ITO57T | 473 (403) | 0.886 | 0.617 | 0.472 | **0.730** | 0.434 |
| Durability | ITO58M | 389 (339) | 0.931 | 0.868 | 0.548 | **0.897** | 0.254 |
| Durability | ITO66T | 592 (273) | 0.909 | 0.385 | **0.555** | 0.439 | 0.482 |
| Durability | UWB1.289 | 1,294 (921) | 0.559 | 0.531 | 0.550 | **0.593** | 0.499 |

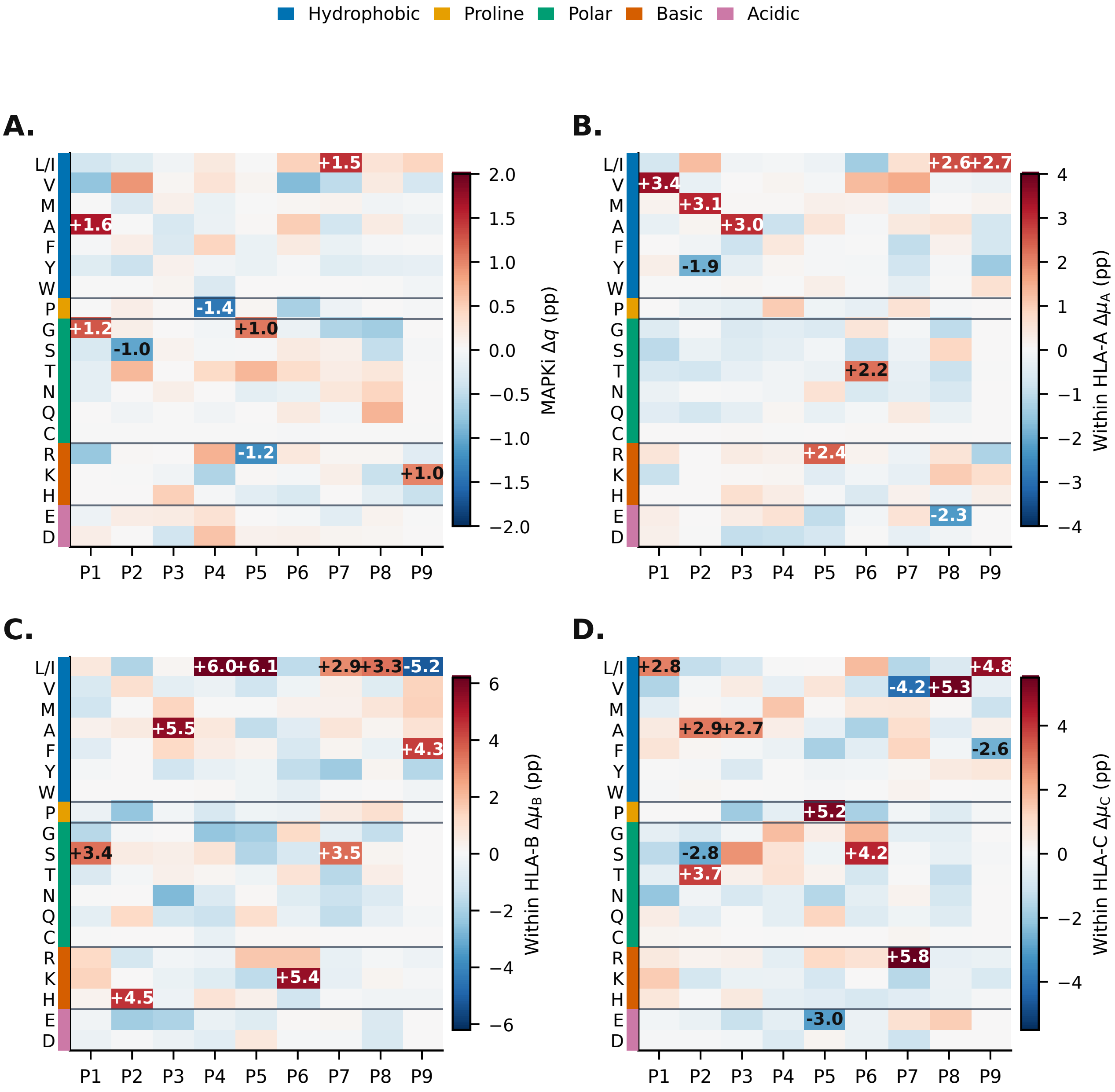


**Figure S6. Pooled MAPK-inhibitor and locus-stratified IFN-$\gamma$ $19 \times 9$ ($I = L$) chemistry-grouped diverging shift heatmaps across peptide positions P1–P9.** **A.** Mean paired repertoire compositional shift ($\Delta q$, percentage points) across 25 MAPK-inhibitor contrasts. **B–D.** Conditional within-locus motif remodeling ($\Delta\mu_\ell$, percentage points) across IFN-$\gamma$ contrasts inside MHCflurry-assigned ($\leq 500\,\mathrm{nM}$) HLA-A (**B**), HLA-B (**C**), and HLA-C (**D**) sub-repertoires. Rows follow a fixed five-class chemistry grouping (hydrophobic, proline, polar, basic, acidic), confirming coordinated P9 hydrophobic enrichment and internal P1–P8 remodeling when locus identity is held fixed.

**Table S14. Positional P1–P9 ablations ($I = L$), multi-allele HLA supertype baseline convergence, and HLA-A/B/C affinity diagnostics.**

| **A. Positional subset, single-position, drop-one, and locus-stratified 9-mer motif benchmarks ($I = L$ harmonized)** | | | | |
|---|---|---|---|---|
| **Positional / locus specification** | **Features** | **16-lin. LOLO** | **Strict LOSO** | **SK-Mel-28 (8-run / drug-4)** |
| Full (P1–P9) 9-mer motif [PosAA180] | 171 | 0.916 | **0.788** | **1.000** / **1.000** |
| All non-anchor residues, P1, P3–P8 | 133 | 0.744 | 0.644 | **1.000** / **1.000** |
| Anchors (P2, P9) [Anchor40] | 38 | **0.948** | 0.560 | 0.667 / 0.250 |
| Bulge-AA (P4–P7) [Pos80] | 76 | 0.736 | 0.556 | 0.500 / 0.500 |
| Flank (P1, P3, P8) | 57 | 0.656 | 0.484 | 0.833 / 0.500 |
| Pooled-AA [AA20] | 19 | 0.648 | 0.396 | 0.167 / 0.000 |
| Drop P1 / Drop P2 / Drop P4 / Drop P9[a] | 152 each | 0.928/0.904/0.888/0.964 | 0.776/0.704/0.720/0.788 | 0.167/1.000/1.000/1.000 |
| Only P1 / Only P2 / Only P4 / Only P9[a] | 19 each | 0.560/0.916/0.828/0.876 | 0.216/0.836/0.728/0.368 | 1.000/0.833/0.500/0.750 |
| Locus-stratified mass shifts ($\Delta(w_\ell \mu_\ell)$, HLA-A/B/C) | 513 | 0.788 | 0.724 | **1.000** / **1.000** |
| Within-HLA-A / Within-HLA-B / Within-HLA-C ($\Delta\mu_\ell$)[a] | 171 each | 0.880/0.492/0.760 | 0.812/0.376/0.868 | 0.917/0.167/0.833 |
| Conditional HLA-A/B/C locus shares ($\Delta w^{\text{cond}}_{\text{A,B,C}}$) | 2 df | 0.936 | 0.924 | 0.833 / 0.500 |
| **B. Baseline multi-allele HLA supertype convergence (Jensen–Shannon divergence in bits) and HLA-A/B/C binding diagnostics** | | | | |
| **Comparison stratum / locus** | **Pairs / 9-mers** | **P2 / P9 JSD (bits)** | **Anchor P2+P9 JSD** | **Additional diagnostic** |
| Single four-digit HLA allele pairs | 703 pairs | 0.671 / 0.527 | 0.599 | Full P1–P9 JSD 0.320 bits |
| Disjoint per-locus pairs (HLA-A / B / C) | 74/76/93 | — | 0.458/0.514/0.316 | Compact C1/C2 dimorphism |
| Full donor baselines (0 shared 4-digit HLAs) | 66 pairs | 0.301 / 0.419 | **0.360** ($-39.8\%$) | 95.5% share $\geq 1$ supertype |
| HLA-A best-matched benchmark ligands | 40,772 | Base share 75.3% | Med. $\text{IC}_{50} = 32.4$ nM | 1.6% $>$ 500 nM (1.0% $>$ 1 $\mu$M) |
| HLA-B best-matched benchmark ligands | 17,652 | Base share 14.3% | Med. $\text{IC}_{50} = 44.2$ nM | 2.5% $>$ 500 nM (+7.5 pp IFN-$\gamma$) |
| HLA-C best-matched benchmark ligands | 8,891 | Base share 7.2% | Med. $\text{IC}_{50} = 36.9$ nM | **11.6**% $>$ 500 nM (7.4$\times$ vs. A) |

[a] For multi-model summary rows (Drop $P_k$, Only $P_k$, and Within-HLA-A/B/C), Column 5 reports 8-run SK-Mel-28 AUROC for each listed sub-model; corresponding 4-run drug-treated wt-vs.-dr concordance for Within-HLA-A/B/C is 1.000/0.250/0.500.

### S8 Unified Notation, Eleven-Cohort Characteristic Matrix, and Per-Task Machine Learning Specification

To provide a single consistent computational reference across all modeling tasks in the main manuscript, Tables S15 and S16 standardize mathematical symbols, cohort characteristics, observation units, input features ($X$), targets ($Y$), holdout/cross-validation splits, and primary evaluation metrics. Throughout, index $s$ denotes an individual biological sample, $d$ denotes a donor or cell lineage (unique DNA and HLA genotype), $c$ denotes a paired within-donor perturbation contrast (treated minus matched control), $p$ denotes a canonical 9-mer peptide, $g$ denotes a parent human protein/gene, and $\ell \in \{\mathrm{A}, \mathrm{B}, \mathrm{C}, \mathrm{U}\}$ denotes post hoc MHCflurry-assigned HLA-I locus group (with U retaining $> 500$ nM unassigned mass).

**Table S15. Unified mathematical notation glossary and 11-cohort characteristic matrix.**

**A. Unified symbol glossary and representation crosswalk**

| Symbol | Biological & assay meaning | Mathematical role / space |
|---|---|---|
| $a_{sp} \geq 0$ | Raw MS precursor intensity of 9-mer $p$ eluted from all HLA-I alleles in sample $s$ | Raw nonnegative MS readout |
| $\pi_{sp}$ | Relative surface share $a_{sp}/\sum_{p'} a_{sp'}$ removing global HLA-I yield | Simplex vector $\pi_s \in \Delta^{\lvert\mathcal{P}\rvert-1}$ |
| $\Phi \in \mathbb{R}^{d \times \lvert\mathcal{P}\rvert}$ | Sequence-only feature matrix (no gene names or HLA genotypes); column $\phi(p)$ | Linear map (e.g., $9 \times 20$ one-hot) |
| $q_s = \Phi\pi_s$ | Collective repertoire summary of sample $s$ (e.g., Full P1–P9, Anchors P2/P9, Bulge-4c P4–P7) | Unpaired feature vector $x_s \in \mathbb{R}^d$ |
| $\Delta q_c = q_{c,1} - q_{c,0}$ | Within-donor paired shift (treated $t = 1$ minus matched control $t = 0$ in lineage $d$) | Paired ML input $x_c \in \mathbb{R}^d$ |
| $y_c \in \{0, 1\}$ | Perturbation class label (1: IFN-$\gamma$; 0: MAPKi; or 1: drug-sensitive response) | Supervised binary target $Y$ |
| $\hat{s}_c, \sigma(\hat{s}_c)$ | Logistic log-odds $\hat{\beta}^\top x_c + \hat{b}$ and posterior probability $1/(1 + e^{-\hat{s}_c})$ | Held-out ranking score (AUROC) |
| $w_{\ell,t}, \mu_{\ell,t}$ | Post hoc donor-allele MHCflurry ($\leq 500$ nM) locus mass share and conditional $9 \times 19$ motif | Kitagawa–Oaxaca $\Delta q = \sum_\ell \Delta w_\ell \bar{\mu}_\ell + \sum_\ell \bar{w}_\ell \Delta\mu_\ell$ |

**B. Eleven-cohort characteristic matrix (✓ = present; — = absent/not applicable)**

| Cohort | Model type | In vivo | Paired | HLA | Multi-rep. | Assays & primary manuscript role |
|---|---|---|---|---|---|---|
| Stopfer CDK4/6i | 4 mel. lines | — | ✓ | ✓ | ✓ | HLA-I TMT, RNA; channel provenance audit |
| Newey PDO | 4 CRC PDOs | — | ✓ | ✓ | ✓ | HLA-I LFQ, Prot, RNA; 8/35 contrasts, Fig. 1B |
| Velz Medullo. | 28 tumors | ✓ | — | — | — | HLA-I LFQ, RNA, 850k meth.; Fig. 1B–C |
| Bathini MHC1-TIP | 3 PDOs + A375 | — | ✓ | ✓ | ✓ | Mild-acid HLA-I, Prot; 3/35 contrasts, Fig. 5, 7 |
| Chong Ovarian | UWB1.289 | — | ✓ | ✓ | ✓ | HLA-I LFQ, Prot; 1/35 contrast, Fig. 5, 7 |
| Shapiro HAP1 | 11 CRISPR KOs | — | ✓ | ✓ | ✓ | HLA-I LFQ, Prot; ERAP1/TAPBP/TAP1-2, Fig. 6 |
| Abelin MONTE | 10 LUAD tumors | ✓ | — | ✓ | ✓ | 6-omic (FT + noIP); Ub & ERAP1 in vivo, Fig. 4 |
| Stopfer MEKi | 6 mel. + xenog. | Part. | ✓ | ✓ | ✓ | HLA-I TMT, RNA, Prot, Ub; 13/35 contrasts |
| Bernhardt pSILAC | 3 mel. (wt/dr) | — | ✓ | ✓ | ✓ | pSILAC HLA-I, Prot; 10/35 contrasts + SK-Mel-28 |
| Carré $\beta$-cell | ECN90 + islets | Part. | ✓ | ✓ | ✓ | HLA-I LFQ; frozen IFN-$\alpha$ validation, Fig. 2C |
| Aranha HAP1 | 4 KOs ± IFN-$\gamma$ | — | ✓ | ✓ | ✓ | HLA-I LFQ, DIA Prot; frozen KO validation, Fig. 2C |

### S9 Cohort Provenance and Reproducibility Manifest

All 11 public multi-omic cohorts are referenced throughout the main text by first-author or consortium cohort names defined in Table 1, alongside full repository provenance in Table S17.

### S10 Within-Allele Sibling Divergence and Locus-Stratified Bulge Ablations

To confirm that within-protein sibling-peptide divergence under IFN-$\gamma$ (main Figure 1D) is not driven solely by mixing peptides presented on different HLA-I loci or allotypes, Table S18 stratifies all eight proteome-matched

**Table S16. Per-task machine learning and statistical evaluation specification across all nine analytical modules.** The 35-contrast paired benchmark combines 10 IFN-$\gamma$ contrasts (Newey 4, Bathini 3, Chong 1, Bernhardt 2) and 25 MAPKi contrasts (Newey 4, Stopfer 13, Bernhardt 8) across 16 unique human lineages (with SK-Mel-28 appearing in both Stopfer and Bernhardt, purged from training whenever held out).

| Task (Figures) | Unit & $n$ | Input $X$ | Target $Y$ | Validation split | Metric & headline result |
|---|---|---|---|---|---|
| T1. Proteome elasticity (Fig. 1D) | Surviving pep $p$ (8 contrasts) | Parent $\Delta \log_2 \text{Prot}_g$ | Peptide $\Delta \log_2 \text{Pep}_p$ | OLS + SE disatt. + 500× noise null | $R^2 = 0.4$–$15.6\%$ ($\leq 17.8\%$ disatt.); 2.5–13.2× sibling split |
| T2a. Unpaired vs. paired PDO (Fig. 1B) | Obs. $s$ ($n = 34$, 4 PDOs) | Unpaired $q_s$ vs. paired $(q_s, q_{s'})$ | IFN-$\gamma$ vs. TRAM | Leave-one-PDO-out (4 folds) | Unpaired BA 0.500 vs. paired conc. 0.984–1.000 |
| T2b. Tumor biopsy decode (Fig. 1B–C) | Patient $s$ ($N = 28$) | Unpaired $q_s$ (6 rep. families) | 4 subgroups; prolif. & angio. | $k = 4$ cluster; LOO ridge; partial $r$ | RNA–pep ARI 0.030; prolif. MSE 0.991–1.008 |
| T3. Cross-genotype decode (Fig. 2A, 3) | Paired contrast $c$ ($n = 35$, 16 lin.) | $\Delta q_c \in \mathbb{R}^{171}$ (Full P1–P9 + ablations) | IFN-$\gamma$ (1) vs. MAPKi (0) | 16-fold LOLO & lineage-purged 5-fold LOSO | Pooled OOF AUROC: 0.948 LOLO (0.916 $I = L$), 0.788 LOSO |
| T4. Kitagawa–Oaxaca (Fig. 2B) | Same $n = 35$ contrasts | Frozen $\hat{\beta}$ on $\Delta q_{\text{bet}}$ & $\Delta q_{\text{wit}}$ | Same $y_c$ (no refit) | Same frozen LOLO / LOSO folds | LOSO gap: 76.8% within (AUROC 0.796), 23.2% between (0.780) |
| T5. Frozen external validation (Fig. 2C) | ECN90; 4 HAP1 KOs ×3 reps | $\Delta q_{\text{ext}} \in \mathbb{R}^{171}$ | IFN-$\alpha$ / IFN-$\gamma$ ($Y = 1$) | Zero-shot frozen 35-contrast model | Score +4.857 ($P = 0.992$) $\beta$-cells; +3.154/+9.062 TAP1/2-KO |
| T6. Zero-HLA resistance (Fig. 2D) | pSILAC runs (14 tr, 8 test) | $\Delta q_c \in \mathbb{R}^{171}$ (and unseen 9-mers) | Sensitive MAPK response | Ma-Mel-63a + UKE $\rightarrow$ SK-Mel-28 (0 HLAs) | 8-run AUROC 1.000 ($P = 0.0357$); DiD +10.18 / +7.76 |
| T7. MONTE LUAD in vivo (Fig. 4) | 7,594 genes; 9,910 pairs; 10 pts | Prot, Ub, Phos, Ac, APPM, ERAP1 | HLA-I/II yield, breadth, length | HC3; 2-way FE + CGM; 10! perm. | Ub $\beta = +0.199$; 2-way +0.0565; ERAP1 $r = -0.745$ ($p = 0.0023$) |
| T8. HAP1 11-KO gatekeepers (Fig. 6) | 15,130 WT peps (11 KOs) | KO gene × length × FT_SIGNAL | KO retention ($\geq 2/3$) & $\Delta \log_2$ | Same-day batch + topology matching | ERAP1 OR 1.41 vs. TAPBP 0.45; signal 83–89% vs. 18.9% |
| T9. Antigen persistence (Fig. 7) | Baseline pep $p$ ($N = 6{,}998$, 4 bgs) | 9 $t = 0$ features ($\text{Pep}_0$, Aff, B, ...) | Retention, high-occ., durability | 4-fold LOBO + gene-disjoint LOBO | High-occ. AUROC 0.872 ($\text{Pep}_0$ 0.869); durability Aff 0.635 |

**Table S17. Public cohort accessions, representation definitions, and quantitative verification summary (fixed random seed 20261116).**

| Cohort / Analysis Module | Accessions & Primary Scope | Quantitative Specification & Verification |
|---|---|---|
| Cross-study paired transfer & follow-up | PXD017407, GSE144373, PXD014017, PXD031634, PXD029860, GSE185284, PXD054097 | Representation tiers R0–R5b (Bulge-4c [Coarse96], Count96, Pooled-AA [AA20], Bulge-AA [Pos80], Flank, Anchors [Anchor40], Full P1–P9 [PosAA180] DB/$I = L$, MDA); rank 67 (66 affine); 35-contrast roster, Kitagawa–Oaxaca decomposition, and SK-Mel-28 case study |
| Independent external validation | PXD045265, PXD045211, PXD085470, PXD085506 | Frozen 35-contrast Full (P1–P9, $I = L$) decoder evaluated on Carré ECN90 $\beta$-cells ± IFN-$\alpha$ and Aranha isogenic HAP1 WT/*ERAP1*/*TAP1*/*TAP2*-KO ± IFN-$\gamma$ with matched DIA proteomes |
| Elasticity & medulloblastoma admixture | PXD043770, GSE238195, GSE250586 | Primary medulloblastomas ($N = 28$), replicate reliability ($\hat{\rho}_{\text{Pep}}$, $\hat{\rho}_{\text{Prot}}$), sibling-split nulls; linear-regression $R^2$ disattenuation and stromal/HLA-I partial correlation audit |
| Six-omic LUAD & topology curation | MSV000090437 | Serial flow-through (FT) and independent non-depleted (noIP) workflows; UniProt FT_SIGNAL cleavage spans; within-gene two-way demeaning ($t_9$ $P = 0.0085$), 2SLS check, and exact 10! ERAP1 permutation ($P = 0.00233$) |
| Censoring, HAP1 11-KO, & persistence | PXD065279, PXD006939, PXD056426 | Baseline $\text{Pep}_0/\text{Prot}_0$; 11 CRISPR APPM knockouts (exact 2020-11-27 WT batch for *TAP1*/*TAP2*); $N = 6{,}998$ baseline ligands; linear intensity-gain ratios, exact signal-span audit, and out-of-background RidgeCV checks (58/58 automated checks passed) |

perturbation contrasts by exact donor four-digit HLA-I allele ($\leq 500$ nM MHCflurry or deposited four-digit calls). Conditioning on exact four-digit HLA-allele fixed effects kept partial parent-protein $R^2$ low (0.35%–17.61%; equal-gene-weighted 0.15%–14.22%), and pair-level $> 2$-fold divergence among same-gene, same-exact-allele pairs remained far above replicate-noise expectations in ITO57T (44.4% vs. 7.1%; top-half baseline abundance 35.2% vs. 2.1%) and UWB1.289 (46.5% vs. 4.2%; top-half abundance 51.0% vs. 3.5%), as well as in pulsed-SILAC Ma-Mel-63a (47.7% at 24 h and 51.6% at 72 h), whereas TGF-$\beta$-treated A375 (10.4% vs. 11.8% noise) and MEKi-treated SKMEL5 (2.5%) remained at baseline noise. Cross-locus B-versus-A pairs diverged even more sharply in HLA-B-responsive backgrounds (ITO58M 68.8% of genes, mean $\mathrm{B} - \mathrm{A} = +1.01$; UWB1.289 86.9%, $+1.33$).

Table S19 tests whether stratifying central TCR-bulge features (P4–P7) across HLA-A, HLA-B, and HLA-C rescues cross-study transfer without anchors. Exact Kitagawa decomposition of the mass-weighted $3 \times$ Bulge-4c shift $\Delta(w_\ell \mu_\ell) = \bar{\mu}_\ell \Delta w_\ell + \bar{w}_\ell \Delta \mu_\ell$ shows that 77.1% (0.262/0.340) of its strict LOSO gain above chance arises from locus-share shifts $\Delta w_\ell$ (which a constant bulge profile carrying only $\Delta w_\ell$ reproduces at 0.948 LOLO / 0.960 LOSO), whereas unweighted $3 \times$ Bulge-AA reaches 0.792 LOLO / 0.696 LOSO across the 35-contrast benchmark and 1.000 within-organoid paired concordance (cross-PDO AUROC 0.688) in same-era 2018 Newey organoids ($n = 34$).

**Table S18. Within-exact-4-digit-HLA-allele parent-protein partial $R^2$ and pair-level sibling divergence ($> 2\times$) across all eight proteome-matched perturbation contrasts ($\leq 500$ nM MHCflurry or deposited four-digit alleles).**

| Contrast | Peps | Part. $R^2$ | Pairs | Same-all. $> 2\times$ | Noise null | Top-50% (null) | B vs. A genes |
|---|---|---|---|---|---|---|---|
| ITO57T (IFN-$\gamma$) | 914 | 3.12% | 171 | **44.4**% | 7.1% | 35.2% (2.1%) | 46.2% (13) |
| ITO58M (IFN-$\gamma$) | 877 | 17.61% | 91 | 19.8% | 4.1% | 13.3% (0.9%) | 68.8% (48) |
| ITO66T (IFN-$\gamma$) | 357 | 5.97% | 55 | 14.5% | 2.8% | 4.0% (2.3%) | 25.0% (8) |
| UWB1.289 (IFN-$\gamma$) | 1,552 | 1.49% | 316 | **46.5**% | 4.2% | 51.0% (3.5%) | 86.9% (61) |
| Ma-Mel-63a 24 h (IFN-$\gamma$) | 2,040 | 0.35% | 604 | **47.7**% | — | 52.2% | 72.9% (181) |
| Ma-Mel-63a 72 h (IFN-$\gamma$) | 1,904 | 1.57% | 504 | **51.6**% | — | 50.7% | 75.2% (161) |
| A375 (TGF-$\beta$) | 1,554 | 6.05% | 135 | 10.4% | 11.8% | 2.8% (2.3%) | 21.1% (76) |
| SKMEL5 (100 nM MEKi) | 1,414 | 3.76% | 355 | 2.5% | 0.1% | 6.5% (0.1%) | 3.8% (130) |

**Table S19. Locus-stratified central-bulge ($3\times$Bulge) ablations, exact share-versus-remodeling decomposition, and Newey organoid concordance ($I = L$ harmonized, $35$ contrasts).**

| Representation / decomposition component | Features | 16-lin. LOLO | Strict LOSO | SK-Mel-28 (8 / 4) | Newey paired conc. |
|---|---|---|---|---|---|
| Full (P1–P9) 9-mer motif [PosAA180] | 171 | 0.916 | 0.788 | 1.000 / 1.000 | 0.938 |
| Cond. HLA-A/B/C locus shares ($\Delta w^{\text{cond}}$) | 2 df | 0.936 | 0.924 | 0.833 / 0.500 | 0.729 |
| Pooled Bulge-AA (P4–P7) / Bulge-4c | 76 / 96 | 0.736 / 0.724 | 0.556 / 0.448 | 0.500 / 0.250[a] | 0.953 / 0.984 |
| $3\times$ Bulge-4c Weighted $\Delta(w_\ell \mu_\ell)$ | 288 | 0.916 | 0.840 | 1.000 / 1.000 | 0.938 |
| Share component $\bar{\mu}_\ell \Delta w_\ell$ (77.1% LOSO gain) | 288 | 0.936 | 0.904 | 0.500 / 0.500 | — |
| Remodeling component $\bar{w}_\ell \Delta \mu_\ell$ (22.9% LOSO gain) | 288 | 0.820 | 0.720 | 0.833 / 1.000 | — |
| Constant bulge profile carrying only $\Delta w_\ell$ | 288 | 0.948 | **0.960** | 0.667 / 0.500 | — |
| $3\times$ Bulge-4c Unweighted ($\geq 20$ peps/locus) | 288 | 0.704 | 0.456 | 0.917 / 1.000 | 0.569 |
| $3\times$ Bulge-AA Unweighted ($\geq 20$ peps/locus) | 228 | 0.792 | 0.696 | 0.417 / 0.000 | **1.000** |
| $3\times$ Non-Anchors (P1, P3–P8) Unweighted | 399 | 0.712 | 0.676 | 1.000 / 1.000 | 0.844 |

[a] 8-run SK-Mel-28 AUROC for Pooled Bulge-AA (0.500) and Pooled Bulge-4c (0.250); both give 0.500 on the 4 drug-treated runs. Removing sparse loci ($N = 33$ contrasts) gives 0.909 LOLO / 0.826 LOSO for $3\times$ Bulge-4c Weighted.

[2] Melissa Bernhardt, Anne Rech, Marion Berthold, Melina Lappe, Jan-Niklas Herbel, Florian Erhard, Annette Paschen, Bastian Schilling, and Andreas Schlosser. SILAC-based quantification reveals modulation of

the immunopeptidome in BRAF and MEK inhibitor sensitive and resistant melanoma cells. *Frontiers in Immunology*, 15:1490821, 2025. doi: 10.3389/fimmu.2024.1490821.

[3] Jennifer G. Abelin, Erik J. Bergstrom, Keith D. Rivera, Hannah B. Taylor, Susan Klaeger, Charles Xu, Eva K. Verzani, C. Jackson White, Hilina B. Woldemichael, Maya Virshup, Meagan E. Olive, Myranda Maynard, Stephanie A. Vartany, Joseph D. Allen, Kshiti Phulphagar, M. Harry Kane, Suzanna Rachimi, D. R. Mani, Michael A. Gillette, Shankha Satpathy, Karl R. Clauser, Namrata D. Udeshi, and Steven A. Carr. Workflow enabling deepscale immunopeptidome, proteome, ubiquitylome, phosphoproteome, and acetylome analyses of sample-limited tissues. *Nature Communications*, 14(1):1851, 2023. doi: 10.1038/s41467-023-37547-0.

[9] Alexia Carré, Fatoumata Samassa, Zhicheng Zhou, Javier Perez-Hernandez, Christiana Lekka, Anthony Manganaro, Masaya Oshima, Hanqing Liao, Robert Parker, Annalisa Nicastri, Barbara Brandao, Maikel L. Colli, Decio L. Eizirik, Jahnavi Aluri, Deep Patel, Marcus Göransson, Orlando Burgos Morales, Amanda Anderson, Laurie Landry, Farah Kobaisi, Raphael Scharfmann, Lorella Marselli, Piero Marchetti, Sylvaine You, Maki Nakayama, Sine R. Hadrup, Sally C. Kent, Sarah J. Richardson, Nicola Ternette, and Roberto Mallone. Interferon-$\alpha$ promotes HLA-B-restricted presentation of conventional and alternative antigens in human pancreatic $\beta$-cells. *Nature Communications*, 16(1):765, 2025. doi: 10.1038/s41467-025-55908-9.

[10] John Sidney, Bjoern Peters, Nicole Frahm, Christian Brander, and Alessandro Sette. HLA class I supertypes: a revised and updated classification. *BMC Immunology*, 9:1, 2008. doi: 10.1186/1471-2172-9-1.
